# Accounting for testing effort reshapes the hierarchy of human T-cell antigens

**DOI:** 10.64898/2026.12.05.770409

**Authors:** Amir Asiaee, Simon Mallal

## Abstract

Public T-cell epitope catalogs often omit negative and untested pairs, letting large proteins and common human leukocyte antigen (HLA) alleles dominate raw counts. Matching statistical denominators to the three reporting regimes across human T-cell screens—complete donor-by-peptide matrices, allele-carrier class I counts, and hit-only tables—separates per-test recognition from antigen length and screening effort. Across 16,215 SARS-CoV-2 CD4^+^ tests in protein-pool-reactive donors, spike led raw hits (138) but fell to fourth of six proteins per test (4.4%). Compact accessory protein ORF8 (21.3%) and membrane protein M (17.6%) led nucleocapsid (7.6%) and spike across depth, shared-donor, and HLA adjustments. In an independent COVID-19 cohort, normalization narrowed nucleocapsid’s whole-protein lead over M, while membrane hotspots topped published nucleocapsid peaks. Among published active-tuberculosis epitopes from *Mycobacterium tuberculosis*, multi-copy peptides from duplicated genes recurred in *≥* 2 patients over fourfold more often than single-copy epitopes (50% versus 12%; odds ratio 7.53). This enrichment replicated in latent tuberculosis (62% versus 27%; odds ratio 4.39). Within screened libraries, predicted HLA class I binding breadth and conservation lacked consistent cross-cohort signal, whereas source protein best ranked recurrent CD4^+^ peptides across held-out blocks. Future screens should publish positive, negative, and untested tables with HLA genotypes. Vaccine panels should evaluate compact viral proteins (M; ORF8 pending validation) and multi-copy bacterial antigens alongside spike.

## Introduction

For vaccine designers and T-cell immunologists, a central practical question is which pathogen peptides reliably trigger T-cell responses across genetically diverse people. Pathogens encode hundreds to tens of thousands of candidate peptides, yet human T-cell responses focus on a narrow fraction of any proteome [1, 2]. Prominence inside one host and shared recognition across a population represent distinct immunological properties. Immunodominance describes a within-host hierarchy in which a few specificities dominate one individual’s repertoire [3, 4]. By contrast, Oseroff and colleagues defined immunoprevalence as the between-host frequency of recognition across diverse major histocompatibility complex (MHC) haplotypes, the inherited genes encoding peptide-presenting proteins. In human responses to vaccinia, the smallpox vaccine poxvirus, they showed that within-host dominance and between-host prevalence can diverge [5]. A peptide that dominates one donor’s response can therefore be a poor universal target if few other people recognize it.

Measuring between-host recurrence accurately requires knowing both which donors responded to a peptide and how many donors were tested without responding. Curated repositories such as the Immune Epitope Database (IEDB) and T-cell receptor databases VDJdb and McPAS-TCR catalog published epitopes and antigen-specific receptor sequences [6–8]. Yet these resources vary in how completely they log tested negatives and rarely preserve complete donor-by-peptide tables. Consequently, large proteins and common human leukocyte antigen (HLA, the human MHC) alleles dominate epitope catalogs simply because they contribute more peptides and are tested more often [9]. Separating the positive hit rate per tested donor–peptide pair from protein size and testing effort is therefore essential for vaccine antigen selection and diagnostic peptide-pool design across HLA-diverse populations.

Missing negative-test counts are especially consequential in SARS-CoV-2. Prior surveys showed that roughly 80% of immunoprevalent CD8 epitopes lie outside spike [10], and that total CD4 T-cell responses spread broadly across spike, membrane (M), nucleocapsid (N), and non-structural proteins [11–13]. However, few published CD4 epitopes have a confirmed presenting HLA class II allele, and summed whole-protein responses mix per-peptide hit rate with protein length and response amplitude. In two-stage peptide screens, investigators first test whole-protein pools and then test individual peptides only in donors whose pool scored positive. Dividing positive hits by directly tested donor–peptide pairs then yields the per-test CD4 hit rate among donors reactive to that protein. That rate directly tests whether compact viral proteins achieve higher per-peptide recognition than large structural antigens such as spike.

High-throughput epitope screens pair defined peptide libraries with donor-level outcomes, yet published studies fall into three distinct reporting regimes: (i) complete three-state donor-by-peptide matrices recording positive, negative, and untested pairs; (ii) positive peptide–HLA hits paired with allele-carrier or scored-test counts; and (iii) hit-only tables omitting unreactive peptides [14]. To test how matching the statistical denominator to each reporting regime reshapes antigen hierarchies, we selected one benchmark human T-cell screen from each regime spanning an acute RNA virus and a persistent intracellular bacterium. For SARS-CoV-2, we analyzed the Tarke convalescent CD4 screen using activation-induced surface markers (AIM) [12] alongside the Saini CD8 screen using DNA-barcoded peptide–HLA class I multimers to detect physical T-cell binding [15]. For *Mycobacterium tuberculosis*, we analyzed the Panda active-tuberculosis screen measuring IFN-*γ* release by FluoroSpot [16]. With roughly 100-fold greater coding capacity than SARS-CoV-2, *Mycobacterium tuberculosis* carries highly conserved T-cell targets [17] and expanded families of duplicated, closely related genes. It also elicits broad CD4 repertoires across latent and active infection [18–20]. Pairing both pathogens allowed us to test whether sequence conservation, predicted HLA binding, or encoding across multiple duplicated gene copies explains shared human recognition across contrasting immune niches.

Accounting for testing effort produced two biological surprises that reshape how T-cell antigen hierarchies are read. First, SARS-CoV-2 spike leads raw CD4 hit counts, yet dividing by tested donor–peptide pairs among protein-reactive donors drops spike to fourth of six evaluable proteins. Instead, two compact non-spike proteins—open reading frame 8 (ORF8) and M—reach 4.8-fold and 4.0-fold higher per-test hit rates than spike. Second, in *Mycobacterium tuberculosis*, epitopes shared across multiple duplicated gene copies recur across patients far more broadly than single-copy epitopes. By contrast, standard HLA-binding and conservation scores fail to separate recurrent from rare targets once peptides pass initial library filters. We then evaluated external consistency in two independent human cohorts: the Heide COVID-19 CD4 screen of M, N, and E [13, 21] and the Lindestam Arlehamn latent-tuberculosis screen [22].

## Results

We first quantified the reconstructable tested denominators and depth distributions across our three benchmark screens. Next, we evaluated how accounting for tested pairs reorders the SARS-CoV-2 CD4 hierarchy and whether duplicated *Mycobacterium tuberculosis* genes track broader patient recognition, assessing external consistency in independent COVID-19 (M, N, and E) and latent-tuberculosis cohorts. Finally, we tested whether predicted HLA binding breadth, cross-strain conservation, or peptide-level models explain recurrence beyond the parent protein.

### Reconstructable denominators across the three reporting regimes

To establish the exact sample sizes and testing depth available in each regime, we reconstructed the donor–peptide records across all three benchmark screens (Figure 1, Supplementary Table S8). In the complete-matrix regime, the Tarke SARS-CoV-2 class II screen [12] preserves a full three-outcome peptide-by-donor table separating tested negatives from untested pairs. Because Tarke and colleagues assayed individual peptides by AIM CD4 testing only in donors who first responded to the parent protein pool, all class II rates represent per-test CD4 hit rates (yields) among protein-reactive donors. Of 1,925 listed peptides, 1,504 had at least one CD4 test (16,529 tested pairs across 48 matrix donors). To ensure reliable response-rate estimates and enable class II HLA adjustment, we required at least five HLA-typed donors per peptide. This filter retained 1,248 peptides tested in 10 to 17 donors across 41 HLA-typed donors, totaling 16,215 tested pairs (hereafter called tested calls; Figure 1B). Because zero peptides were tested in 5 to 9 donors, minimum cutoffs of 5 and 10 select identical peptide sets. Overall, 8.7% (109 of 1,248) of retained peptides were recurrent, recognized by at least two tested donors.

**Figure 1:**
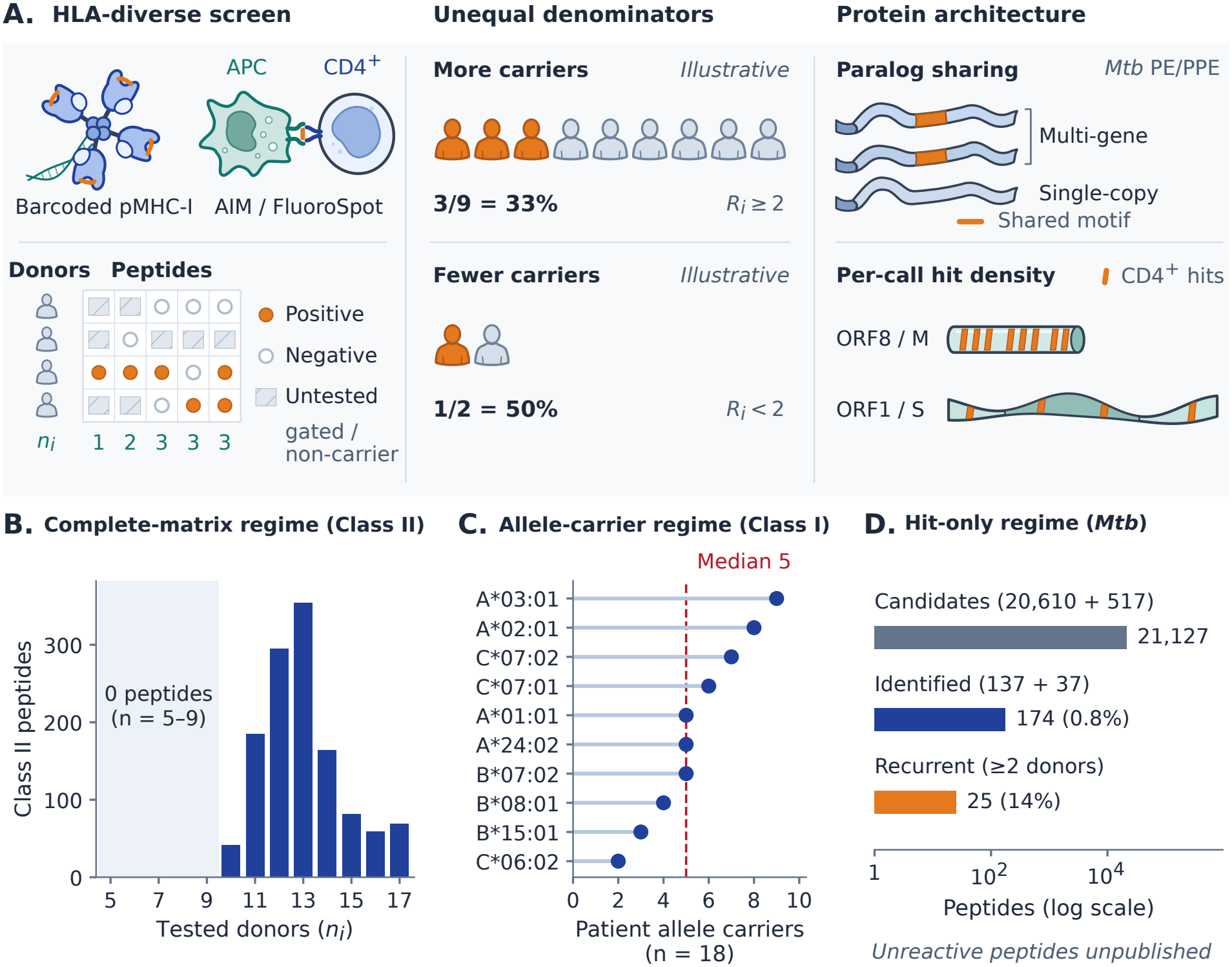
Reconstructable tested matrices across the three primary human T-cell screens. **A.** Conceptual schematic of the barcoded pMHC class I multimer, AIM CD4, and IFN-*γ* FluoroSpot screens (left), showing how unequal tested-donor counts (*n_i_*) inflate raw responder counts (*R_i_*) relative to responder proportions (*p̂_i_* = *R_i_/n_i_*) in illustrative cohorts (center), alongside the two structural hypotheses tested: multi-gene paralog sharing in *Mycobacterium tuberculosis* and high per-call CD4 hit density in compact SARS-CoV-2 proteins (right). **B.** Complete-matrix regime (Class II): tested-donor depth (*n_i_*) across the 1,248 retained SARS-CoV-2 class II peptides (from 1,925 listed and 1,504 tested peptides; shaded region marks zero peptides at *n_i_* = 5–9). **C.** Allele-carrier regime (Class I): patient carrier counts across the ten HLA class I alleles screened in 18 COVID-19 patients in Saini et al. (range 2 to 9 carriers; dashed red line, median of 5). **D.** Hit-only regime (*Mycobacterium tuberculosis*): the Panda *Mycobacterium tuberculosis* IFN-*γ* FluoroSpot screen narrows 21,127 candidates (20,610 predicted peptides plus 517 overlapping peptides from known antigens) to 174 identified epitopes (0.8%; 137 discovery plus 37 net additions) and 25 recurrent epitopes (*≥* 2 donors; 14% of identified); unreactive peptides are not published.

In the allele-carrier regime, the Saini SARS-CoV-2 class I DNA-barcoded multimer screen [15] lacks a full donor-by-peptide matrix, publishing instead counts of donors carrying each HLA allele alongside scored peptide–allele tests. Saini and colleagues screened 3,141 peptide–allele pairs across ten class I alleles in 18 screened COVID-19 patients (16 positive, 2 with zero hits; drawn from 41 genotyped cases). Two healthy comparison cohorts tested pre-existing cross-reactivity: 18 pre-pandemic donors and 18 high-risk seronegative donors (from 20 genotyped). Patient carrier counts varied 4.5-fold across alleles, from 2 to 9 donors (median 5; Figure 1C). Summing carriers gave 16,852 potential patient tests versus 12,622 library-matched scored observations (companion healthy-cohort totals in Supplementary Tables S5 and S8). In patients, 89% (110 of 123) of positive peptide–allele hits were private hits recognized by just one person (spanning 122 unique peptides because one peptide scored positive on two HLA-C alleles).

In the hit-only regime, the Panda *Mycobacterium tuberculosis* IFN-*γ* FluoroSpot screen [16] does not publish unreactive library peptides or per-peptide tested-donor counts. That study screened 21,127 candidate peptides (20,610 HLA-predicted peptides plus 517 overlapping peptides from known antigens) in 21 mid-treatment active-TB participants. Its published table reports 174 identified epitopes: 137 from the discovery library plus 37 unique additions from overlapping antigens (Figure 1D). Within that table, 14% (25 of 174) had at least two reported responders (23 with two and 2 with three). Because Panda’s discovery figure lists up to five responders, those table counts cannot be read as a simple union of discovery and extension cohorts (Supplementary Table S8). Without unreactive peptides, our *Mycobacterium tuberculosis* analyses evaluate relative recurrence within the 174 published epitopes rather than proteome-wide per-test rates. Thus, matching the estimand to each reporting regime restricts proteome-wide per-test comparisons to the Tarke class II matrix, per-carrier HLA-breadth tests to Saini class I, and within-hit-table recurrence comparisons to Panda *Mycobacterium tuberculosis*.

### Per donor–peptide test, ORF8 and membrane protein elicit CD4 responses more efficiently than spike across the SARS-CoV-2 proteome

Does SARS-CoV-2 spike remain the dominant CD4 antigen once we divide positive responses by the number of donor–peptide tests actually performed? Strikingly, accounting for testing effort flips the viral antigen hierarchy (Figure 2A). Spike plunges from first by raw hits to fourth of six evaluable proteins by per-test CD4 hit rate among protein-reactive donors, while two compact non-spike proteins—ORF8 and M—climb to the top. Spike generated more raw positive CD4 hits than any other viral protein (138 hits, versus 98 for M, 87 for N, 78 for ORF1, 54 for ORF8, and 29 for ORF3a). Yet that raw count advantage reflected the volume of peptides and calls assayed. Spike contributed 253 retained peptides, more than any other structural or accessory protein. By comparison, the retained set included 82 peptides in N, 53 in ORF3a, 43 in M, and only 23 in ORF8, alongside 794 peptides across ORF1 (including 388 in nsp3). Four small ORFs (ORF7a, E, ORF6, and ORF10) had zero or one tested donor per peptide and fell below the five-donor cutoff.

**Figure 2:**
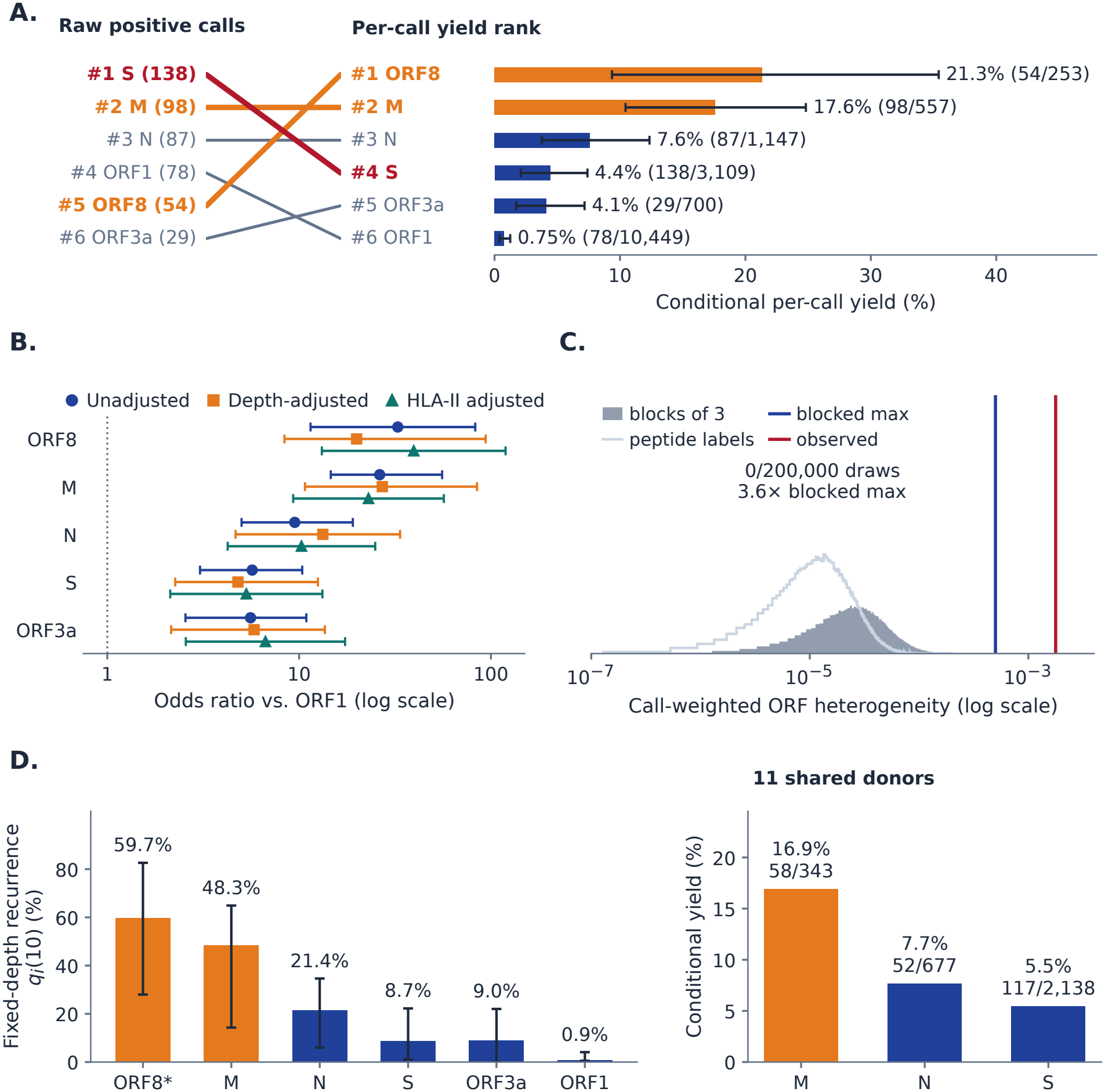
Accounting for testing effort flips the SARS-CoV-2 CD4 hierarchy, placing ORF8 and M far ahead of spike across sensitivity checks. **A.** Paired rank-reversal slopegraph (left) linking raw positive CD4 calls to conditional per-call yield ranks across the six evaluable viral proteins, aligned with horizontal conditional yields, 95% donor-cluster bootstrap intervals (2,000 donor resamples), and positive-over-tested call counts (right). Spike (red) drops from first by raw hits to fourth by yield, while ORF8 and M (orange) lead. **B.** Odds ratios relative to ORF1 on a log scale under unadjusted beta-binomial (blue) and depth-adjusted beta-binomial (orange) models with 95% donor-cluster bootstrap intervals, alongside 17-allele class II HLA-adjusted call-level logistic models with two-way clustered 95% intervals (teal). **C.** Empirical label-permutation null distributions for call-weighted between-ORF heterogeneity across 200,000 draws permuting contiguous blocks of three overlapping 15-mers (shaded gray) or individual peptides (light outline). Vertical lines mark the blocked null maximum (blue) and observed heterogeneity (red; 0 of 200,000 exceedances, 3.6 times the largest permuted value, exact Monte Carlo *P* = 5.0 *×* 10*^−^*^6^). **D.** Exact hypergeometric fixed-depth recurrence *q_i_*(10) equalized to 10 tested donors across all 1,248 peptides with 95% donor-cluster bootstrap intervals (left; asterisk marks ORF8’s interval computed over the 1,390 of 2,000 draws retaining *≥* 10 tested donors), paired with conditional yields among the 11 identical donors tested on M, N, and spike (right; M 16.9%, N 7.7%, spike 5.5%).

Dividing positive hits by directly tested donor–peptide calls revealed a sharp per-test advantage for compact non-spike proteins (Figure 2A, Supplementary Table S1). The per-test hit rate among reactive donors peaked in ORF8 at 21.3% (54 of 253 calls across 23 peptides) and M at 17.6% (98 of 557 calls), followed by N at 7.6% (87 of 1,147 calls). Yields dropped steeply in spike to 4.4% (138 of 3,109 calls), ORF3a to 4.1% (29 of 700 calls), and the large ORF1 polyprotein to 0.75% (78 of 10,449 calls; used as the reference protein for comparisons). Per tested pair, ORF8 outperformed spike by 4.8-fold, N by 2.8-fold, and ORF1 by 29-fold; M exceeded spike by 4.0-fold and N by 2.3-fold. By peptide-level recurrence (peptides recognized by at least two donors), spike ranked fifth of six evaluable proteins at 10.7% (27 of 253). Spike merely tied M in raw recurrent peptide count even though M is nearly sixfold shorter. Nearly two-thirds of tested peptides recurred in ORF8 (65.2%, 15 of 23) and M (62.8%, 27 of 43). Recurrence fell to 26.8% (22 of 82) in N, 13.2% (7 of 53) in ORF3a, and 1.4% (11 of 794) in ORF1 (Supplementary Table S1). On a per-peptide basis, compact accessory and membrane proteins therefore pack helper T-cell targets far more densely than spike.

### ORF8 and membrane protein remain the leading CD4 antigens across sensitivity analyses, and membrane hotspots recur in an independent COVID-19 cohort

To test whether sequence overlap between adjacent 15-mers, donor clustering, unequal testing depth, or shared HLA alleles could explain why ORF8 and M outrank spike, we ran five sensitivity analyses; all confirmed that ORF8 and M consistently share the top two spots among antigen-reactive donors, while their internal order remains unresolved (Figure 2B–D, Supplementary Figure S1C; Supplementary Tables S1 and S6). First, because adjacent 15-mer peptides overlap by 10 residues, we shuffled protein labels in consecutive three-peptide blocks across 200,000 permutations to preserve local sequence overlap. Zero permutations matched the observed spread in response rates across viral proteins (3.6 times the largest permuted value; Figure 2C). Restricting to three strictly non-overlapping peptide subsets also kept ORF8 and M on top while spike remained fourth or fifth (Supplementary Table S1).

Second, models accounting for donor-level clustering and peptide-to-peptide variability preserved a large gap between ORF8/M and N or spike (Figure 2B). Relative to ORF1, unadjusted beta-binomial odds ratios with donor resampling reached 32.7 for ORF8 and 26.3 for M versus 9.5 for N and 5.7 for spike. Adjusting for the number of donors tested per peptide reversed M (27.1) ahead of ORF8 (19.9). By contrast, test-level models accounting for repeated tests within donors and overlapping peptides, or controlling for each donor’s baseline reactivity, kept ORF8 ahead of M (Supplementary Table S1). All 23 ORF8 peptides shared the same 11 tested donors, whereas M peptides spanned depths 12, 13, and 15, preventing a direct equal-depth contrast. Separately, the direct ORF8/M per-call yield ratio was 1.21 (paired whole-donor bootstrap 95% CI 0.48–2.50, *P* = 0.66), leaving their internal order unresolved.

Third, to remove differences in how many donors were tested per peptide, we evaluated exact hypergeometric recurrence *q_i_*(10), the probability of at least two responders in a random subset of 10 tested donors (Figure 2D, Supplementary Table S6). Mean equal-depth recurrence stayed highest in ORF8 (59.7%) and M (48.3%), more than double N (21.4%). Rates fell over fivefold lower in ORF3a (9.0%), spike (8.7%), and ORF1 (0.9%). Under whole-donor resampling, 610 of 2,000 draws left all ORF8 peptides below depth 10, so ORF8’s 95% percentile interval (28.0%–82.6%) is conditional on the 1,390 eligible draws. Fourth, restricting to overlapping donor subsets preserved the same hierarchy without parametric modeling. Among the 11 donors tested on M, N, and spike (3,158 of 4,158 possible calls; one donor completed all three panels), M led at 16.9% (58 of 343). That rate was more than double N (7.7%, 52 of 677) and triple spike (5.5%, 117 of 2,138; Figure 2D right). Among the three donors tested across all four focal proteins (821 of 1,203 calls; none completed all four), ORF8 (14.5%) and M (11.1%) held the top point estimates over spike (8.4%) and N (3.9%; Supplementary Table S6).

Fifth, ORF8 and M retained their lead after accounting for measured donor class II HLA genotypes. We linked complete four-digit HLA-DPB1, HLA-DQB1, and HLA-DRB1 genotypes across all 41 CD4-tested donors. Surprisingly, the 11 donors tested on ORF8 carried the *lowest* average pairwise HLA sharing across the proteome (0.089 across 18 DRB1 alleles). By contrast, the 17 donors tested on spike carried the *highest* sharing (0.165 across 11 DRB1 alleles; Supplementary Figure S1C). Adjusting test-level logistic regression models for all 17 non-redundant common class II HLA alleles kept ORF8 (odds ratio 39.6 versus ORF1) and M (23.0) far above N (10.3) and spike (5.3). The direct HLA-adjusted ORF8/M odds ratio was 1.72 (95% CI 0.52–5.66; Figure 2B, Supplementary Tables S1 and S6).

We next tested how normalizing by the number of tested pairs behaves in an independent COVID-19 CD4 cohort reported by Heide and colleagues [13, 21] (Supplementary Figure S1A, Supplementary Table S7). Unlike Tarke’s direct ex vivo screen restricted to pool-positive donors, Heide and colleagues expanded T cells in vitro for 10 days and assayed 135 overlapping 15-mers without first pre-screening donors for whole-protein reactivity. They tested 34 patients on 43 M and 10 E peptides, and 30 of those 34 patients on 82 N peptides (4,262 calls total; spike and ORF8 were not tested). Because N contributes nearly twice as many peptides as M, raw positive counts favored N over M by 2.02-fold (462 versus 229). Dividing by tested pairs compressed that N-to-M ratio sharply to 1.199 (patient-bootstrap 95% CI 1.037–1.387, two-sided *P* = 0.022). Whole-protein yields reached 18.8% (462 of 2,460) for N, 15.7% (229 of 1,462) for M, and 14.1% (48 of 340) for E. Across the 30 common patients tested on all three proteins (715 positives in 4,050 calls), N still edged out M (18.8% versus 15.9%; N/M ratio 1.182, *P* = 0.016), while E yielded 16.0% (Supplementary Table S7). Whole-protein yield thus slightly favored N over M in Heide, opposite to Tarke’s M-over-N ordering, across cohorts differing in expansion, pre-screening, and participants.

On Heide’s separate Table S6 single-peptide summary, two published C-terminal M hotspot frequencies (residues 146–160 at 72.2% and 176–190 at 66.7%) topped all 29 published N peaks (maximum 56.25%) and E (36.1%). Both M hotspots matched exact sequences recognized in nearly half of tested Tarke donors (42%, 5 of 12; and 46%, 6 of 13). However, Table S6 omits participant IDs and implies common denominators of 36 for M and E (26/36, 24/36, 13/36) and 32 for N (18/32), differing from the 34 and 30 patients in the whole-protein summaries (Supplementary Table S7). Together, both cohorts confirm that compact non-spike proteins achieve high per-call CD4 yields, while whole-protein ordering between M and N differed across cohorts.

### Epitopes encoded by multiple *Mycobacterium tuberculosis* paralogs are recognized by more patients with active tuberculosis

In a bacterium whose proteome is 100-fold larger than SARS-CoV-2 and rich in duplicated gene families, does encoding an identical peptide across multiple paralogous genes broaden T-cell recognition across patients? In the Panda active-tuberculosis screen [16], multi-gene *Mycobacterium tuberculosis* epitopes recurred across patients more than four times as often as single-copy epitopes (Figure 3A–B, Supplementary Table S2). Across all 174 identified epitopes, 6.9% (12 of 174) map to multiple source genes (two to five loci). Half of multi-gene epitopes recurred in at least two patients (50%, 6 of 12) versus just 12% (19 of 162) of single-copy epitopes (odds ratio 7.53; Spearman *ρ* = 0.298 with responder count). Checking every sequence against the standard H37Rv laboratory reference proteome sharpened this split (Figure 3A–B). Exact H37Rv multi-copy epitopes recurred at 67% (6 of 9) versus 12% (17 of 144) for verified single-copy epitopes (odds ratio 14.94). Sequences lacking an exact H37Rv match recurred at 9.5% (2 of 21; 15-strain clinical matching details in Supplementary Table S2).

**Figure 3:**
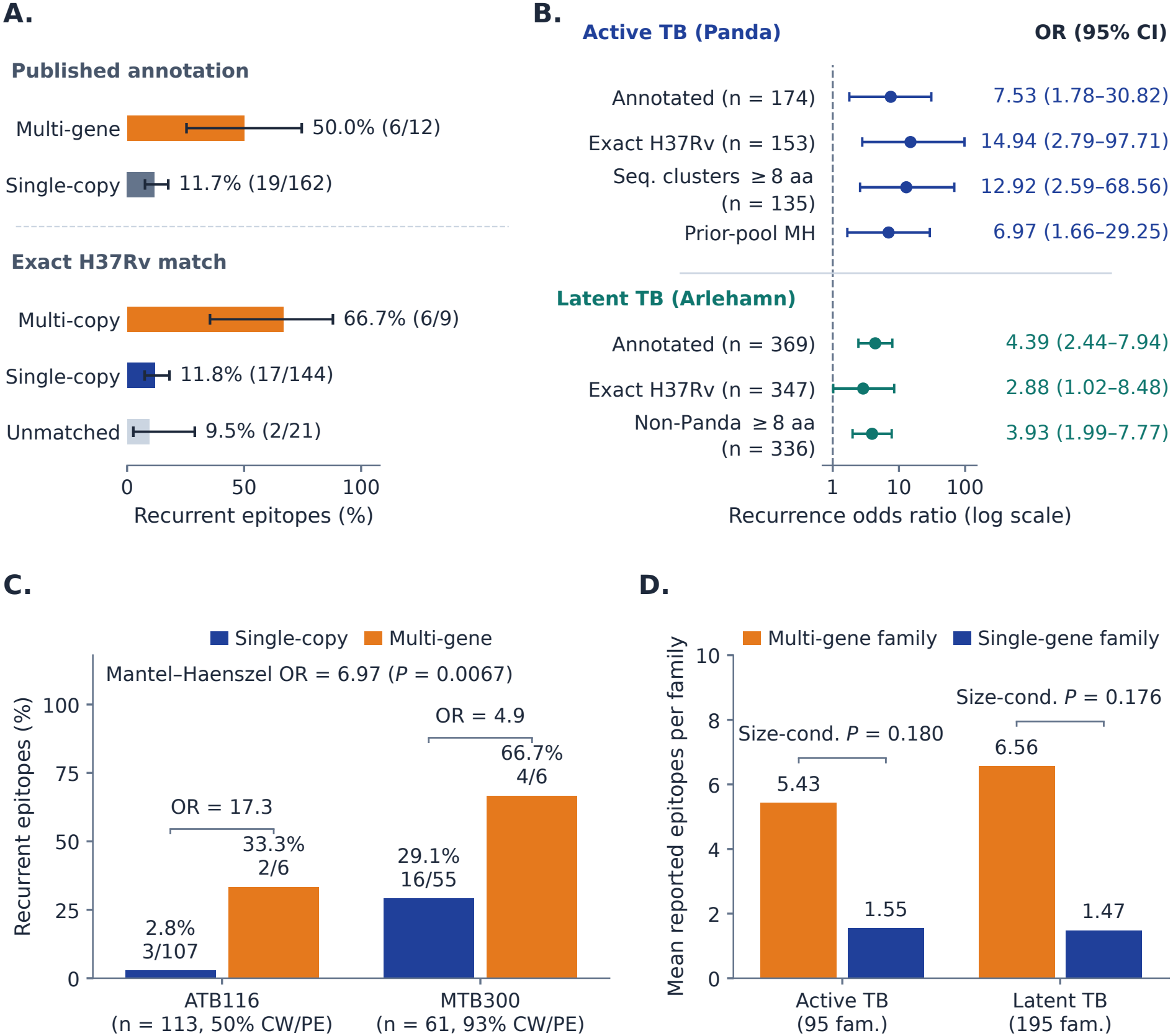
Paralogous gene multiplicity is associated with *Mycobacterium tuberculosis* epitope recurrence at the peptide level across active and latent tuberculosis, while family-level collapse confounds family size with opportunity. **A.** Active-TB recurrence (*≥* 2 reported responders in Panda Supplementary Data 1) with Wilson 95% confidence intervals grouped by published annotation (multi-gene 50.0% [6/12] versus single-copy 11.7% [19/162]) and exact H37Rv reference matching (multi-copy 66.7% [6/9], verified single-copy 11.8% [17/144], and unmatched 9.5% [2/21]). **B.** Combined peptide-level recurrence odds ratios (log scale, right-aligned OR and 95% CI) across active TB (Panda, navy: annotated primary, exact H37Rv, *≥* 8-aa sequence clusters, and prior-pool Mantel–Haenszel) and independent latent TB (Lindestam Arlehamn, teal: annotated primary, exact H37Rv, and *≥* 8-aa non-Panda sequence-purged). **C.** Prior-pool stratification separating ATB116 (*n* = 113, 50% cell-wall/PE-PPE [CW/PE]) from pre-curated MTB300 (*n* = 61, 93% CW/PE): multi-gene epitopes recur more often than single-copy epitopes in both sub-libraries (OR 17.3 and 4.9; Mantel–Haenszel OR 6.97, *P* = 0.0067). **D.** Mean reported epitopes per gene family in active TB (95 families: 5.43 multi-gene versus 1.55 single-gene) and latent TB (195 families: 6.56 versus 1.47); overhead brackets report exact family-size-conditioned one-sided enrichment tests (*P* = 0.180 active, *P* = 0.176 latent).

To rule out inflation from overlapping peptides, repetitive sequence motifs, or downstream validation filtering, we applied five peptide-level filters, each of which preserved or strengthened the signal (Figure 3B, Supplementary Table S2). Merging overlapping peptides (*≥* 8 shared contiguous residues) into 135 distinct sequence clusters yielded 60% recurrence (6 of 10) for multi-gene clusters versus 10% (13 of 125) for single-copy clusters (odds ratio 12.92). We also tested four stricter exclusion filters. Two masked repetitive low-complexity sequences (removing 22.7% of proline-glutamate/proline-proline-glutamate [PE/PPE] epitopes) or dropped the 13 epitopes (7.5%) absent from all 15 *Mycobacterium tuberculosis* complex (MTBC) reference proteomes. Two others restricted analysis to the 156 epitopes (90%) routed to intracellular cytokine staining (ICS) pools, alone or with low-complexity masking. Across all four subsets, odds ratios rose to 10.67–14.71 as the same six recurrent multi-gene epitopes survived while the single-copy pool narrowed from 162 to 127 (Supplementary Table S2). By contrast, five-nearest-neighbor amino-acid composition matching could supply at most three distinct multi-gene controls per 25-peptide draw (two with ICS matching), leaving the observed six unreachable; we therefore retired that test rather than drawing inference on composition confounding (Materials and methods). Multi-gene copy count did not merely stand in for sequence conservation, correlating weakly and negatively with 15-strain conservation (*ρ* = *−*0.138). Epitope–gene attributions among the 25 recurrent hits collapsed from 36 raw links to 19 non-overlapping clusters and 30 attributions. These were led by classic secreted and PE/PPE targets: Rv0288 (TB10.4), Rv3875 (ESAT-6), Rv3874 (CFP-10), Rv1196 (PPE18), Rv1361c, and Rv3019c.

Auditing how Panda assembled the 174-epitope table revealed a striking methodological surprise (Figure 3C, Supplementary Tables S3 and S9). At first glance, all 25 recurrent epitopes (100%) fell inside cell-wall/cell-processes or PE/PPE functional categories versus 64.9% of all 174 epitopes. Yet Panda’s table partitions into two mutually exclusive prior-annotation strata: ATB116 (113 epitopes, 49.6% cell-wall/PE-PPE, 4.4% recurrent) and the pre-curated MTB300 megapool of known TB antigens (61 epitopes, 93.4% cell-wall/PE-PPE, 32.8% recurrent). Because MTB300 supplies 80% (20 of 25) of all recurrent hits and is nearly all cell-wall/PE-PPE, separating the two strata sharply weakens broad functional-category enrichment (*P* = 0.027 in ATB116; *P* = 0.194 in MTB300). By contrast, multi-gene enrichment persists inside *both* strata separately: odds ratios remain high in ATB116 (17.33; 33.3% versus 2.8%) and MTB300 (4.88; 66.7% versus 29.1%). Combining both prior-annotation strata in a stratified Mantel–Haenszel test gave an odds ratio of 6.97 (95% CI 1.66–29.25, *P* = 0.0067), and restricting to cell-wall/PE-PPE epitopes alone yielded 5.24 (*P* = 0.014; Figure 3B–C). Without checking prior-pool provenance, combined hit tables can mistake pre-curated megapool enrichment for intrinsic category biology, whereas the multi-gene signal survives stratification intact. These checks establish that individual peptides shared across paralogs recur broadly across patients, raising the question of whether entire multi-gene families are similarly enriched when epitopes are aggregated at the family level (Figure 3D, Supplementary Table S2). Collapsing peptides into 95 non-overlapping gene families and scoring a family recurrent if any member recurred initially gave a strong unadjusted odds ratio of 13.33 (4 of 7 versus 8 of 88, *P* = 0.0044). However, multi-gene families averaged 5.43 reported epitopes versus 1.55 in single-gene families, giving larger families far more chances to include at least one recurrent peptide. Adjusting exactly for the number of reported peptides per gene family removed statistical significance (one-sided enrichment *P* = 0.180). The reproducible enrichment therefore operates at the level of identical multi-copy peptides rather than across whole gene families once unequal family size is accounted for.

### The multi-gene advantage replicates in latent tuberculosis, and the published pool-selection rule explains why breadth and FluoroSpot magnitude cannot be compared inside hit tables

We next tested whether this multi-gene advantage extends from active tuberculosis to latent infection in an independent cohort. Reanalyzing the latent tuberculosis infection (LTBI) screen mapped by Lindestam Arlehamn and colleagues [22] confirmed replication among published T-cell epitopes (369 unique epitopes of mixed or unspecified T-cell phenotype across 29 donor IDs from 28 reported LTBI donors; 123 [33%] recurrent; Figure 3B,D, Supplementary Figure S1B, Supplementary Table S7). Epitopes mapping to multiple *Mycobacterium tuberculosis* loci recurred in 62% (42 of 68) of cases versus 27% (81 of 301) for single-copy epitopes (odds ratio 4.39, Fisher *P* = 1.3 *×* 10*^−^*^7^; Spearman *ρ* = 0.289). Excluding all 21 exact sequence matches shared with Panda (348 epitopes retained) or any peptide sharing *≥* 8 contiguous residues with Panda (336 retained) preserved an odds ratio of 3.93 (*P ≤* 2.4 *×* 10*^−^*^5^). Requiring exact H37Rv matches retained 347 epitopes and reduced multi-copy assignments from 68 to 19, yet enrichment held at 58% (11 of 19) versus 32% (106 of 328 verified single-copy matches; odds ratio 2.88, *P* = 0.043). Only 93 of the 369 epitopes carried explicit CD4 donor labels; restricting both inclusion and recurrence to those records attenuated the estimate to 75.8% (25 of 33) versus 61.7% (37 of 60; odds ratio 1.94, 95% CI 0.69–5.82, *P* = 0.25; Supplementary Table S7). Just as in active TB, grouping into 195 gene families averaged 6.56 versus 1.47 reported peptides per family, and exact family-size adjustment left no significant enrichment (one-sided *P* = 0.176; Figure 3D).

We next asked whether multi-gene epitopes also trigger stronger per-donor cytokine responses in Panda’s active-TB FluoroSpot screen. Auditing Panda’s pool-selection rule showed why donor breadth and hit-table FluoroSpot magnitude cannot be compared directly (Supplementary Figure S1D, Supplementary Table S2). Peptide pools advanced to single-peptide testing whenever they met *either* a high FluoroSpot magnitude cutoff *or* recognition by multiple donors. Under this either-or selection rule, pools recognized by few donors advance only when their cytokine response is high. That selection rule can induce an artificial negative correlation among passing pools (for example, *r* = *−*0.50 analytically under two independent 50–50 binary thresholds; Supplementary Figure S1D top). Empirically, adjusting FluoroSpot spot-forming counts (log_10_(SFC)) for functional category showed no significant association with multi-gene status (slope *−*0.183, 95% CI *−*0.462 to +0.096, *P* = 0.20; Supplementary Figure S1D bottom). Because hit-table magnitudes are subject to this selection rule, the robust biological signal for multi-gene *Mycobacterium tuberculosis* epitopes lies in broader population-level recognition across both active and latent tuberculosis.

### Predicted HLA binding breadth and cross-strain conservation fail to separate recurrent epitopes, whereas parent-protein identity and testing depth drive class II ranking

We next evaluated whether standard sequence predictors—predicted HLA binding breadth or cross-strain conservation—separate broadly recurrent epitopes from rare hits once candidate peptides have entered a human T-cell screen. We matched each predictor to the screen whose denominator supported it. Specifically, we evaluated predicted HLA binding breadth in SARS-CoV-2 class I multimers, cross-strain conservation in both pathogens, and held-out prediction in SARS-CoV-2 class II (the only complete positive-and-negative matrix). Neither binding breadth nor conservation separated recurrent from rare targets, and each failure exposed a distinct design or biological ceiling (Figure 4, Supplementary Table S4).

**Figure 4:**
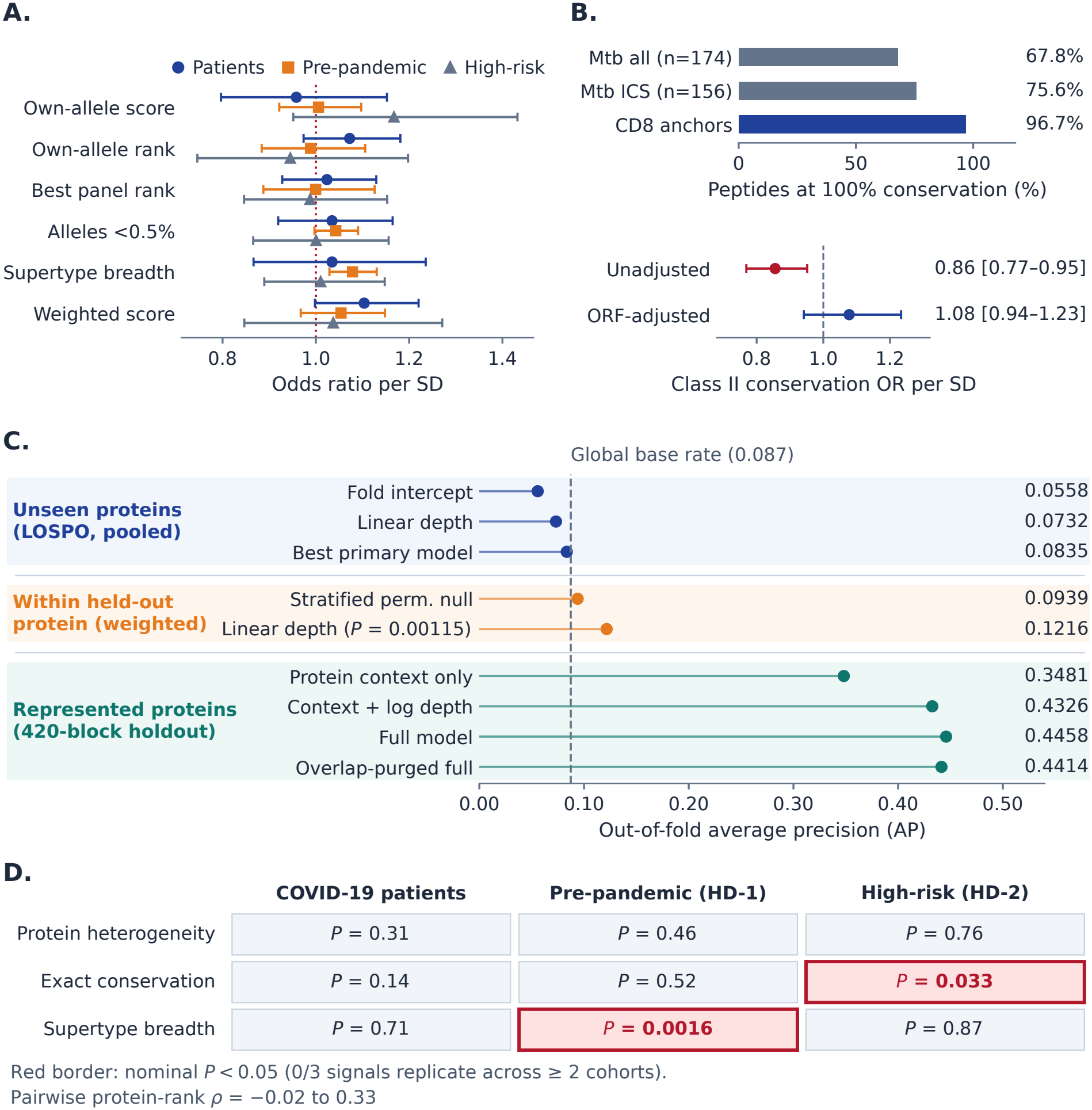
Binding breadth and conservation fail to separate recurrent epitopes, while testing depth and parent-protein identity drive class II ranking. **A.** Carrier-based standardized beta-binomial odds ratios (per SD) and normal 95% confidence intervals for six MHCflurry class I presentation-breadth metrics across COVID-19 patients (navy circles), pre-pandemic donors (HD-1, orange squares), and high-risk seronegative donors (HD-2, slate triangles; 17 of 18 intervals span 1.0; Table S11 scored fits and *t*_9_ *q* = 0.070 in Supplementary Table S4). **B.** Two distinct conservation failures. Top: percentage of epitopes sitting at 100% conservation across 15 MTBC proteomes (67.8% of all 174 *Mycobacterium tuberculosis* epitopes [mean 91.5% recurrent versus 85.5% non-recurrent, Mann–Whitney *P* = 0.63]; 75.6% of 156 ICS epitopes) and across 8 SARS-CoV-2 lineages at class I HLA-binding anchor residues (96.7%). Bottom: SARS-CoV-2 class II conservation odds ratio per SD reversing from an apparent unadjusted negative association (0.86, 95% CI 0.77–0.95) to null after adjusting for parent ORF (1.08, 95% CI 0.94–1.23). **C.** Out-of-fold average precision (AP) for SARS-CoV-2 class II recurrence across three evaluation regimes relative to the 0.0873 global recurrence rate (vertical dashed line): unseen whole proteins scored pooled (navy), unseen proteins scored within each held-out protein (orange; linear depth 0.1216 versus 0.0939 permutation null, *P* = 0.00115), and 420 local three-peptide blocks held out within represented proteins (teal; protein context alone 0.3481, context plus log depth 0.4326, full model 0.4458, and overlap-purged full 0.4414). **D.** Matrix of nominal *P* -values across the three SARS-CoV-2 class I cohorts for protein heterogeneity, exact conservation, and supertype breadth; crimson borders mark nominal *P <* 0.05 (0 of 3 signals replicate across *≥* 2 cohorts; pairwise protein-rank correlations *ρ* = *−*0.02 to 0.33).

In the Saini SARS-CoV-2 class I screen, candidate peptides had already cleared a strict 0.5%–1% NetMHCpan binding threshold before entering the library (Materials and methods, Supplementary Table S9). We evaluated six MHCflurry presentation-breadth metrics (including own-allele rank, multi-allele count, and HLA supertype breadth across functionally grouped alleles) across COVID-19 patients, pre-pandemic donors (HD-1), and high-risk seronegative donors (HD-2). Across all three cohorts, carrier-based standardized beta-binomial odds ratios clustered near 1.0 (0.95 to 1.17 per SD), with 17 of 18 standard-normal 95% confidence intervals spanning 1.0 (Figure 4A). The sole standard-normal false-discovery-rate (FDR) hit—HLA supertype breadth in HD-1 (*P* = 0.0016, Benjamini–Hochberg *q* = 0.0096)—failed to replicate in patients or HD-2. It also lost FDR significance under a small-sample *t*_9_ reference across the 10 viral proteins (*P* = 0.0116, *q* = 0.0698). Refitting all 18 models with published Table S11 scored observations (depth *≥* 1 or *≥* 2) yielded the same non-replicated pattern, with 17 of 18 and 16 of 18 normal intervals spanning 1.0 and HD-1 supertype breadth again losing FDR significance under *t*_9_ (Supplementary Tables S4 and S5). Once peptides pass tight initial HLA-binding filters, remaining differences in predicted HLA-binding breadth yield no replicated predictor of CD8 recurrence.

Cross-strain conservation failed in both pathogens for two completely different reasons (Figure 4B). In *Mycobacterium tuberculosis* and SARS-CoV-2 class I, conservation clustered near its upper bound. Measuring *Mycobacterium tuberculosis* conservation as the fraction of 15 MTBC proteomes carrying an exact peptide match, 67.8% of all 174 epitopes (and 75.6% of the 156 ICS epitopes) were 100% conserved. Conservation did not differ significantly between recurrent and single-responder *Mycobacterium tuberculosis* epitopes (mean 91.5% versus 85.5%, Mann–Whitney *P* = 0.63; 95.3% each inside the ICS subset). Likewise, across eight SARS-CoV-2 lineages from Wuhan-Hu-1 through Omicron BA.5, key class I HLA-binding anchor positions remained 100% conserved in 96.7% of tested pairs, leaving minimal evolutionary variation to test. In SARS-CoV-2 class II, by contrast, conservation appeared *negatively* linked to recurrence before adjustment (odds ratio 0.86 per SD). That inverse trend reflected differences across viral proteins: conserved ORF1 peptides (98% mean conservation) rarely elicit responses (0.75% per call), whereas variant mutations concentrate in spike (84% conservation, 4.4% per call). Adjusting for parent viral protein erased the apparent inverse link (odds ratio 1.08 per SD; Figure 4B bottom, Supplementary Tables S3 and S9).

To test whether peptide-level predictive models can rank recurrent SARS-CoV-2 class II epitopes in an unseen viral protein, we compared seven predictor sets combining sequence conservation, parent-protein identity, and testing depth (included specifically to separate screening-design signal from sequence biology). Models were scored on held-out peptides using average precision (AP), which emphasizes ranking recurrent hits near the top (Figure 4C, Supplementary Table S4). Holding out whole viral proteins across nine folds, every primary model fell below the 8.7% (0.0873) global recurrence rate in pooled AP (training-prevalence baseline 0.0558; best model 0.0835). Pooled scoring depresses baselines because holding out a high-yield protein leaves lower prevalence in training (*r* = *−*0.745). Scoring AP separately inside each held-out protein, weighted by peptide count, showed modest within-protein ranking from linear testing depth alone (0.1216 versus 0.0939 when hit labels were shuffled within each protein, *P* = 0.00115). That gain reflects the screening design rather than the peptide sequence itself. By contrast, holding out local three-peptide blocks inside viral proteins already represented in training boosted pooled AP sharply. From the 0.0873 base rate, the source viral protein alone lifted AP to 0.3481 by separating high- and low-yield proteins across the proteome, rising to 0.4326 with log testing depth and 0.4458 for the full model. Dropping every training peptide that shared even a single residue on the same protein with a test peptide kept full-model AP at 0.4414 (Figure 4C). Knowing which parent protein a peptide belongs to therefore carries far more predictive power across the proteome than peptide sequence features.

Finally, single-cohort signals in the Saini SARS-CoV-2 class I screen failed to replicate across cohorts (Figure 4D, Supplementary Table S4). Pre-pandemic donors showed more recurrent CD8 pairs (40) than COVID-19 patients (13) or high-risk seronegative donors (28), though cohorts differed in allele-carrier opportunities and scored depths (pre-existing cross-reactivity from endemic coronaviruses remains one possible contributor). Protein-level hit rankings correlated weakly across cohorts (*ρ* = *−*0.02 to 0.33). Zero of the three tested signals (differences across viral proteins, exact conservation, or supertype breadth) reached nominal significance in more than one cohort. Together, these evaluations show that parent-protein identity in class II and multi-copy gene architecture in *Mycobacterium tuberculosis* track population-level recurrence far more reliably than sequence conservation or post-filter binding scores.

## Discussion

Matching statistical denominators to the three reporting regimes used across human T-cell screens changes how immunologists should read high-throughput antigen hierarchies. When epitope catalogs report only positive counts or whole-protein reactivity shares, large structural proteins dominate simply because they supply more peptides and more experimental tests. Reconstructing the full donor-by-peptide matrix among antigen-reactive SARS-CoV-2 donors separates per-test hit efficiency from protein length. That normalization drops spike from first place by raw hits to fourth of six evaluable proteins (4.4%), placing two compact proteins—ORF8 (21.3%) and membrane protein M (17.6%)—at the top. Extending this denominator-aware lens to *Mycobacterium tuberculosis* reveals a parallel genomic association: peptides encoded across multiple duplicated genes recur far more broadly across patients in both active and latent tuberculosis than single-copy epitopes.

Normalizing positive hits by directly tested pairs reconciles seemingly conflicting SARS-CoV-2 T-cell surveys. Earlier megapool studies established broad non-spike CD4 immunity, reporting spike, M, and N capturing 27%, 21%, and 11% of total virus-specific CD4 activity versus roughly 5% for ORF8 [11]. That modest 5% whole-virus share fits ORF8’s 21.3% per-test hit rate: ORF8 is a short protein contributing only 23 tested peptides, and hit rates are measured among ORF8-reactive donors. Subsequent work showed that nine viral proteins capture 83% of class II reactivity, a breadth that endures after breakthrough infection and mirrors proteome-wide CD4 mapping in emerging paramyxoviruses [12, 23, 24]. Similarly, Quadeer and colleagues placed roughly 80% of immunoprevalent CD8 epitopes outside spike across 852 convalescent donors [10]. However, sparse confirmed HLA class II restriction records (76 class II versus 635 class I epitopes) prevented a comparable proteome-wide CD4 ranking. Reconstructing 16,215 tested calls now places ORF8 and M firmly above N and spike across every evaluable sensitivity check. Our external analysis of the Heide COVID-19 cohort [13, 21] highlights that whole-protein ordering can still differ across cohorts. After 10-day in vitro expansion without whole-protein pre-screening, per-test normalization shrank nucleocapsid’s raw twofold lead over M to 1.199-fold (18.8% versus 15.7%), even as two C-terminal M hotspots topped every published N peak on Heide’s single-peptide frequency summary.

The high per-test density of CD4 epitopes in ORF8 and M points toward protein-level antigen handling in the MHC class II pathway as a plausible hypothesis. Inside infected cells, ORF8 binds MHC class I molecules and diverts them to autophagic lysosomal degradation [25], blunting CD8 recognition. Yet ORF8 is also abundantly secreted as a soluble protein; extracellular capture by antigen-presenting cells may feed soluble ORF8 directly into endolysosomal MHC class II loading independently of intracellular class I evasion. Such outside-in uptake could allow a small immune-evasion protein to achieve dense CD4 helper recognition across diverse HLA backgrounds—far exceeding large intracellular non-structural proteins like ORF1. Likewise, M is the most abundant virion structural protein and accumulates densely in host ER–Golgi and virion-budding membranes, packing a concentrated exogenous substrate for class II presentation into just 222 amino acids. Because the Tarke cohort was sampled in 2020 before later variants acquired ORF8 mutations and truncations [11, 12, 26], whether ORF8 maintains this high per-test yield in contemporary post-Omicron populations remains an open question.

In *Mycobacterium tuberculosis*, the broader recognition of multi-gene epitopes across active disease [16] and latent infection [22] points to genome redundancy as a plausible structural contributor to bacterial immunoprevalence. Epitopes shared across two to five paralogs can be expressed across distinct regulatory programs, bacterial growth states, and granuloma microenvironments, potentially multiplying priming opportunities across human hosts while buffering against mutation at any single locus. Consistent with that evolutionary balance, long-read assemblies of 151 clinical isolates reveal gene-conversion diversity hotspots exceeding tenfold the genome background at paralogous loci [27]. That rapid paralog turnover echoes our weak negative link between copy count and 15-strain conservation (*ρ* = *−*0.138). Within specialized mycobacterial families, conserved N-terminal domains harbor human T-cell epitopes across repetitive PE_PGRS paralogs [28]. Likewise, mouse studies report that PE/PPE proteins exported by the ESX-5 type VII secretion system induce cross-reactive CD4 responses across homologs, suggesting cross-priming of memory [29]—aligning with the three secreted ESX antigenic islands mapped in latent human tuberculosis [22].

The weak performance of predicted HLA binding breadth and cross-strain conservation inside published hit tables clarifies where sequence filters succeed and where they stall. Multi-allele binding predictors remain indispensable for shrinking whole proteomes into tractable peptide libraries [30]. Once candidates pass a strict binding threshold to enter a screen such as Saini class I, however, remaining binding-score differences yield no replicated discrimination whether divided by allele-carrier counts or by total scored peptide–allele tests. Likewise, evolutionary conservation is a genuine genome-scale hallmark of human *Mycobacterium tuberculosis* epitopes [17, 31] and helps preserve SARS-CoV-2 T-cell cross-recognition across variants [32]. Inside already screened cohorts, conservation either clusters near its ceiling (*Mycobacterium tuberculosis* and SARS-CoV-2 class I anchors) or reflects differences between conserved, low-yield ORF1 and variable spike in SARS-CoV-2 class II.

Our held-out prediction benchmark reinforces this protein-first view of CD4 immunoprevalence. Predicting recurrent epitopes in an unseen viral protein never beat the global base rate in pooled AP; only weighted within-protein scoring revealed modest ranking from testing depth, reflecting screening design rather than peptide sequence. Once the parent viral protein was represented in training, however, parent-protein identity alone drove most of the jump in pooled ranking by separating high- and low-yield proteins, and the full model stayed high after removing every overlapping training peptide. Protein expression, secretion routing, and endolysosomal processing may therefore outweigh isolated peptide sequence motifs in shaping CD4 recurrence. Paired with near-zero cross-cohort consistency in SARS-CoV-2 class I multimers, these results show the limits of sequence-only scoring. Reliable prediction of population-level immunoprevalence requires incorporating parent-antigen biology, cohort HLA composition and locus specialization [33], and—across divergent viral variants—conservation of key HLA-binding residues [34–36].

Several limitations bound these retrospective, exploratory reanalyses. First, Tarke tested individual peptides only in donors reactive to the parent protein pool. All 23 ORF8 peptides were tested in 11 donors versus 12 to 15 for M, and four small ORFs (ORF7a, E, ORF6, and ORF10) were untested or singly sampled. Furthermore, per-peptide class II HLA restriction was unmeasured, so donor-level HLA adjustment cannot identify which exact allele presents each peptide. Second, both *Mycobacterium tuberculosis* cohorts omit unreactive library peptides, limiting conclusions to recurrence among published hits. Grouping epitopes into whole gene families leaves no significant enrichment once reported family size is accounted for (one-sided *P* = 0.180 active, *P* = 0.176 latent). In addition, Panda’s either-or pool selection rule precludes comparing hit-table FluoroSpot magnitudes against donor breadth. Only 25% (93 of 369) of latent-TB epitopes carry explicit CD4 donor labels. Third, Saini class I allele carrier counts remain modest (2 to 9 carriers across 18 patients), and peripheral blood recall across all cohorts may not capture lung-resident T-cell hierarchies.

Pairing complete donor-by-peptide test matrices with infected-cell mass-spectrometry immunopeptidomics and pathogen expression profiling will directly test whether antigen supply drives ORF8/M helper dominance and paralog-driven breadth in humans. Looking further ahead, applying this denominator-aware framework to chronic viral infections could test whether broadly recognized viral antigens anchor autoimmune reactivity. Such analyses could bridge biobank-scale herpesvirus–autoantigen antibody networks [37] with shared viral–self peptide convergence across HLA diversity [38]. Immediately, our findings offer two concrete steps for the field. First, T-cell screening consortia should publish complete three-outcome donor-by-peptide tables (positive, negative, and untested) paired with four-digit HLA genotypes. Second, vaccine and diagnostic designers should evaluate compact non-spike viral proteins—especially structurally conserved M, whereas ORF8’s high 2020 per-test yield must be weighed against deletions and truncations in later variants and awaits independent validation—and multi-copy *Mycobacterium tuberculosis* antigens as candidates alongside spike rather than relying on raw hit counts alone.

## Materials and methods

Each screen was evaluated with sensitivity analyses matched to its denominator structure: resampling clustered by donor, standardization to a fixed testing depth, and class II HLA adjustment in Tarke; carrier-level presentation and conservation models in Saini; collapsing of paralogous gene families and stratification by prior recognition pools in Panda; and external cohort comparisons in Heide and Lindestam Arlehamn.

### Definition of recurrent recognition and fixed-depth recurrence

Our analysis follows three steps. First, for each peptide with published test status, we count responding donors and tested donors while separating untested donor–peptide pairs from tested negatives. Second, where individual outcomes are available, we divide positive responses by directly tested donor–peptide calls to obtain a per-call recognition yield (conditional among antigen-responding donors when pool deconvolution is gated). Third, we compare per-call recognition, fixed-depth recurrence, and paralog multiplicity across antigen groups and gene families.

Formally, for a fixed study *s* and assay endpoint *a*, let *i* index a peptide (or peptide–allele pair in class I) and *d* a donor. Each cell of a reconstructed screen takes one of three states:

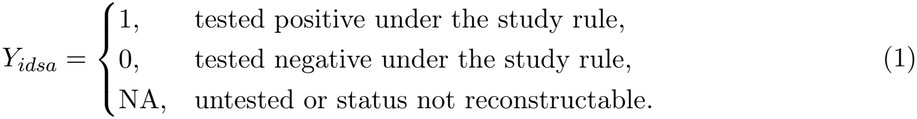

For each peptide with non-empty tested donor set *D_i_*, donor-level recurrence is summarized by

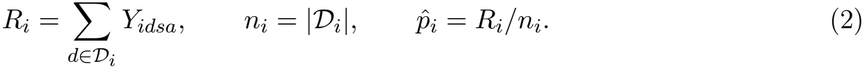

To compare binary recurrence (*R_i_ ≥* 2) across proteins with unequal tested-donor depth *n_i_*, we defined the exact hypergeometric fixed-depth recurrence probability *q_i_*(*m*), the probability that a peptide with *R_i_* positives in *n_i_ ≥ m* tested donors yields at least two positive responses in a random subset of *m* tested donors drawn without replacement:

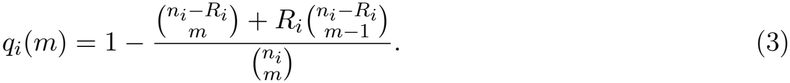

At *m* = 10, all 1,248 retained SARS-CoV-2 class II peptides are eligible (*n_i_ ∈* [10, 17]); sensitivity analyses at *m* = 8 and *m* = 12 and worst-case Manski selection bounds over the 48-donor roster are reported in Supplementary Table S6. Three additional summaries are kept explicit throughout: the peptide responder proportion *p̂_i_* = *R_i_*/*n_i_*; binary peptide-level recurrence (*R_i_ ≥* 2), used for matched controls and cross-validation; and the call-weighted protein conditional yield across peptide set *P*, ∑*_i∈P_ R_i_/∑_i∈P_ n_i_*. Peptides with *n_i_* = 1 are excluded from Tarke class II analyses (with *n_i_≥* 5 as the primary cutoff and *n_i_ ≥* 2 in sensitivity analyses; Saini Table S11 scored-denominator models are evaluated at both depth *≥* 1 and *≥* 2).

### Screen eligibility, denominator reconstruction, and external cohorts

All analyses used previously published, de-identified human T-cell screen datasets and public microbial reference proteomes; no new human subjects were recruited and no additional institutional review board approval was required. Primary studies were eligible if they defined a systematic candidate library, provided exact peptide sequences, stated reproducible positivity thresholds, and supplied an identifiable donor or allele denominator for the target analysis (Supplementary Tables S8 and S10). Each screen was analyzed separately to respect assay readout, tiling step, and HLA restriction.

In the Tarke SARS-CoV-2 class II screen [12], supplementary deconvolution tables and the companion Mendeley Data deposit preserve untested cells, tested negatives, and positive activation-induced marker responses across 1,925 listed peptides, of which 1,504 had at least one recorded CD4 test across 48 matrix donors (16,529 calls; 1,248 peptides and 16,215 calls across 41 CD4-tested donors at depth *n_i_ ≥* 5, with the remaining seven matrix donors contributing no retained CD4 calls). We linked these outcomes to complete 4-digit HLA-DPB1, HLA-DQB1, and HLA-DRB1 genotypes for all 99 cohort donors and all 41 CD4-tested donors. In the Panda *Mycobacterium tuberculosis* IFN-*γ* FluoroSpot screen [16], pools of 20,610 predicted peptides plus 517 overlapping peptides were screened in 21 mid-treatment active-TB participants, and Supplementary Data 1 lists 174 identified epitopes (137 from the discovery arm plus 37 net additions from overlapping peptides) with reported responder counts. All 174 identified epitopes form the primary analysis set; 156 carry downstream PC85 or PC71 ICS validation-pool labels (5.6% [1 of 18] recurrent among the unlabeled versus 15% [24 of 156] among the labeled) and are evaluated in sensitivity analyses (Supplementary Table S9). Mutually exclusive pool annotations for ATB116 (113 epitopes) and previously recognized MTB300 (61 epitopes) partition all 174 epitopes.

In the Saini SARS-CoV-2 class I screen [15], 18 COVID-19 patients were screened with DNA-barcoded multimers (16 yielding positive hits and two with zero), whereas 41 represents the broader genotype inventory combining hospitalized and outpatient cases. Companion cohorts comprised 18 pre-pandemic (HD-1) and 18 screened of 20 genotyped high-risk seronegative (HD-2) donors (per-allele HD-2 carrier denominators were derived from the 20 genotyped records, whereas patient per-allele denominators used Saini’s published patient counts, totaling 16,852, 19,564, and 23,511 carrier opportunities). In addition, we parsed Table S11 to count library-matched scored peptide–allele observations requiring both a fold change and *P* -value (12,622, 13,055, and 11,162 scored observations across patients, HD-1, and HD-2; every positive numerator agreed across all 9,423 cohort-by-pair entries) and refit all 18 presentation models at scored depth *≥* 1 and *≥* 2 (Supplementary Tables S4 and S5). Auditing library selection revealed an exact two-tier NetMHCpan-4.1 binding gate [39]. All 1,868 ORF1ab pairs obeyed a *≤* 0.50% rank threshold (maximum 0.500%), while all 1,273 non-ORF1 pairs (including 22 ORF10 pairs under accession QHI42199.1) obeyed a *≤* 1.00% threshold (maximum 0.998%; Supplementary Tables S3 and S9). Rescoring those 3,141 pairs with MHCflurry 2.2.0 [40] yielded moderate agreement (*ρ* = 0.535), with 3.7% (117 of the 3,141) of pairs ranking as strong binders (*<* 2%) under NetMHCpan yet weak binders (*>* 10%) under MHCflurry. Observed values among positive records across all three cohorts obeyed Saini’s decision rule (log_2_ fold-change *>* 2 and *P <* 0.001; minimum observed log_2_ fold-change 2.012–2.034; Supplementary Table S5), with one peptide (FYYVWKSYV in ORF3a) positive on both HLA-C*06:02 and HLA-C*07:02 (122 unique positive peptide sequences across 123 positive pairs).

For external COVID-19 validation, we parsed all 135 N, M, and E 15-mers from Heide et al. [13, 21]. Each patient with a recorded antigen summary contributed the full peptide count for that antigen (34 patients on 43 M peptides [1,462 calls] and 10 E peptides [340 calls]; 30 of those 34 patients on 82 N peptides [2,460 calls]), giving 4,262 tested calls overall and 4,050 calls across the 30 common patients. Published single-peptide peak responder frequencies were parsed directly from Table S6, where the smallest common integer bases across unrounded frequency entries are 36 for M and E and 32 for N (unverified participant counts). For external latent-TB validation, we parsed all 369 unique epitopes (mixed or unspecified T-cell phenotype; 93 carrying at least one literal CD4-positive donor record across 237 records) across 29 distinct donor identifiers in Table S3 of Lindestam Arlehamn et al. [22] (28 LTBI donors reported in the pool screen; 348 non-Panda sequences; 336 sharing fewer than eight contiguous residues with Panda).

### Primary file parsing and sequence verification

All supplementary tables were parsed directly from published workbooks. In the *Mycobacterium tuberculosis* tables, downstream ICS pool labels (PC85/PC71) and prior recognition membership (ATB116 versus MTB300) were coded separately, and trailing footnote symbols were stripped from nine Rv locus tags. Comparing Panda’s discovery Figure 1b source (115, 15, 4, 2, and 1 peptides at one to five responders) against the 174-row regression table (149, 23, 2, 0, and 0) confirmed that the regression counts cannot be treated as a simple union of discovery and extension cohorts. One patient genotype entry in the class I supplement (block BC111) was recorded as a time value (69:01:01) and was restored to the unscreened allele HLA-A*69:01:01. Paralogous gene copy count in *Mycobacterium tuberculosis* was scored both from source locus tags and by exact substring matching across all 3,906 H37Rv reference protein records (agreeing in exact counts on 150 of 174 rows and partitioning all 174 epitopes into 9 multi-copy, 144 verified single-copy, and 21 H37Rv-unmatched rows). Among the 21 H37Rv-unmatched rows, eight occur in non-H37Rv clinical proteomes and 13 (7.5% of 174) are absent from all 15 complete MTBC panel proteomes (of those 13, eight differ from H37Rv by a single residue and five differ by three to seven residues; Supplementary Table S9). Supplementary Table S3 documents one such reference versus published discrepancy (Rv0288 EDLVRAYHAMSSTHE versus published EDLVRAYHSMSSTHE).

### Feature blocks, cross-validation, and software

In the Saini class I screen, MHCflurry 2.2.0 [40] computed six predicted presentation features across the ten screened alleles: tested-allele score, tested-allele percentile rank, best panel rank, allele count below 0.5% rank (with 1% and 2% cutoffs in sensitivity), HLA supertype breadth [41, 42], and internal cohort carrier-frequency weighting (computed from the 41, 18, and 20 genotyped cohort records rather than external allele-frequency databases or population-coverage models [43, 44]). Exact sequence conservation spanned 15 complete RefSeq MTBC proteomes (H37Rv plus 14 assemblies sampling MTBC diversity [45]) and 8 SARS-CoV-2 lineage proteomes from Wuhan-Hu-1 through Omicron BA.5 [46, 47], supplemented in class I by sequence identity at HLA anchor versus non-anchor positions.

In SARS-CoV-2 class II cross-validation, we fit *L*_2_-regularized logistic regression (*C* = 1.0) with strict in-fold standardization across seven primary feature blocks: linear depth *n_i_*, log depth log(1 + *n_i_*), protein context (one-hot indicators for the six antigen groups), conservation, log depth plus protein context, log depth plus conservation, and all three combined, plus an eighth sensitivity model combining log depth, empirical donor class II HLA richness (count of distinct 4-digit class II alleles across a peptide’s tested donors), and conservation. We evaluated pooled out-of-fold average precision (AP) under leave-one-source-protein-out (9 source proteins, separating individual ORF1 non-structural proteins; training-fold intercept baseline 0.0558) and leave-one-overlap-cluster-out (420 blocks; training-fold intercept baseline 0.0589) splits against the 8.7% global recurrence rate. Because training and held-out prevalences correlated negatively across the nine folds (*r* = *−*0.745), we also computed AP separately inside each held-out protein weighted by its peptide count, benchmarking linear depth (0.1216) against 20,000 protein-stratified permutations preserving each protein’s recurrence count and refitting the training-only depth direction (seed 319710; null mean 0.0939, 22 exceedances, *P* = 0.00115). For the 420-block holdout, we additionally ran an overlap-purged sensitivity removing every training peptide sharing any residue on the same source protein with a held-out peptide in that fold. In class II, minimum-depth thresholds of 5 and 10 donors coincided identically, so only the two-donor cutoff alters inclusion among tested cutoffs (2, 5, and 10). Analyses ran in Python 3.10 (NumPy, SciPy 1.15, pandas, statsmodels 0.14, scikit-learn, MHCflurry 2.2.0) with fixed random seeds.

### Statistical analysis

For peptide *i* with *R_i_* responders out of *n_i_* tested donors, we modeled 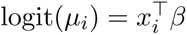 under

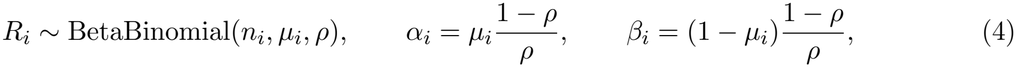

estimating parameters and within-peptide beta-binomial overdispersion *ρ ∈* (0, 1) (distinct from Spearman’s *ρ*) jointly via Nelder–Mead initialization and multi-start L-BFGS-B (maximum absolute gradient *<* 10*^−^*^3^). Because protein-clustered sandwich standard errors have limited degrees of freedom across nine source proteins, we computed SARS-CoV-2 class II confidence intervals and *P*-values via a cluster bootstrap of 2,000 resamples that draws whole donors with replacement (including the paired direct ORF8/M yield ratio and conditional bootstrap support counts for *q_i_*(10), where 610 of 2,000 draws dropped all ORF8 peptides below depth 10). We complemented this with logistic regressions at the call level using two-way Cameron–Gelbach–Miller standard errors clustered jointly on 41 donors and 420 blocks of three overlapping peptides, fixed-effects models within each of the 41 donors, and class II HLA-adjusted models including all 17 linearly independent common 4-digit alleles (HLA-DQB1*02:01 pruned for exact linkage disequilibrium with HLA-DRB1*03:01, including the direct within-model ORF8/M covariance contrast). Class I presentation models clustered finite-sample sandwich standard errors on 10 source proteins, evaluated under both normal and *t*_9_ references across carrier-opportunity and Table S11 scored-observation denominators; within-protein class II depth regressions clustered on 420 three-peptide overlap blocks. Covariates with *>* 99% modal constancy or fewer than ten non-modal rows (e.g., class II peptide length, where 1,247 of 1,248 peptides are 15-mers) were disqualified automatically.

Between-ORF heterogeneity in SARS-CoV-2 class II (measured as the call-weighted variance of ORF response rates) was evaluated over 2 *×* 10^5^ label permutations holding (*R_i_, n_i_*) fixed while shuffling contiguous blocks of three overlapping 15-mers (leaving 411 adjacent cross-block pairs sharing a median of 10 residues; five-peptide blocks and three non-overlapping tiling offsets were run in sensitivity analyses). All Monte Carlo *P*-values use the exact (*b* + 1)*/*(*B* + 1) correction (giving *P* = 5.00 *×* 10*^−^*^6^ for zero exceedances in 200,000 draws, *P* = 0.00115 for 22 in 20,000 draws, and *P* = 0.00150 for 2 in 2,000 draws), alongside null mean, standard deviation, maximum, and standardized separation. Exact Fisher and hypergeometric tests evaluated 2 *×* 2 *Mycobacterium tuberculosis* tables, and single-linkage clustering collapsed epitopes sharing *≥* 8 contiguous residues (135 clusters in Panda) and disjoint connected components of paralogous gene loci (95 families in Panda; 195 in Lindestam Arlehamn). Because larger families have more chances to contain at least one recurrent epitope, we tested family-level enrichment via an exact convolution of stratum-specific hypergeometric distributions conditioning on the exact number of reported epitopes per family. To audit Panda’s either-or pool deconvolution rule *S_i_* = I(*B_i_*= 1 *∨ M_i_* = 1) (where *B_i_* and *M_i_* denote breadth and magnitude threshold indicators, and *S_i_* denotes pool selection), we verified that independent symmetric Bernoulli(0.5) inputs induce an exact conditional collider correlation from selection of Corr(*B, M | S* = 1) = *−*0.50 and fit category-adjusted log_10_(SFC) regressions on multi-gene status across all eight functional categories. Two-sided Mann–Whitney tests compared conservation between recurrent (*R_i_≥* 2) and non-recurrent peptides (*R_i_*= 1 in *Mycobacterium tuberculosis*; *R_i_* = 0 tested pairs in SARS-CoV-2 class I). In *Mycobacterium tuberculosis*, five-nearest-neighbor composition-matched and composition-plus-ICS-matched control draws (matching length and *k* = 5 Euclidean nearest neighbors in 20-amino-acid frequencies) were bounded by maximum bipartite matching to at most 3 distinct multi-gene controls per 25-peptide draw (2 in provenance-matched draws), rendering the observed 6 unreachable and retiring the 5-NN multiplicity test; the separate provenance-matched functional-category test remained valid (2 of 2,000 exceedances, *P* = 0.0015; Supplementary Table S3). Low-complexity masking flagged single-residue fraction *≥* 0.5, Shannon entropy *<* 1.5 bits, homopolymer runs *≥* 4, or minimum 12-mer Wootton–Federhen complexity *<* 2.2 bits. Benjamini–Hochberg false-discovery control was applied within declared feature families per screen. Large language model tools were used during manuscript preparation for editorial restructuring, prose refinement, and LaTeX formatting under author supervision; all statistical analyses, numerical results, citations, and scientific conclusions were independently verified by the authors.

## Data availability

All datasets reanalyzed in this study are publicly available from the supplementary files and Mendeley Data deposit (doi:10.17632/xjzk7gg8b7.1) of Tarke et al. [12], the supplementary files of Saini et al. [15], Panda et al. [16], Heide et al. [13, 21], and Lindestam Arlehamn et al. [22]. The 15 complete RefSeq *Mycobacterium tuberculosis* complex assemblies retrieved on May 23, 2026 are GCF_000195955.2 (H37Rv reference), GCF_002116835.1, GCF_014899965.1, GCF_014899985.1, GCF_014900555.1, GCF_017901095.1, GCF_030566105.1, GCF_030566675.1, GCF_033124885.1, GCF_033125685.1, GCF_040208985.1, GCF_040208995.1, GCF_040209205.1, GCF_040209325.1, and GCF_963525475.1. The eight SARS-CoV-2 proteomes retrieved the same day span ancestral NC_045512.2 and representative Alpha (B.1.1.7), Beta (B.1.351), Gamma (P.1), Delta (B.1.617.2), and Omicron (BA.1, BA.2, BA.5) records from NCBI nuccore.

## Code availability

All parsing, statistical modeling, permutation, external validation, and figure-generation scripts, together with reproducible R Markdown walkthroughs and machine-readable result files, are publicly available at https://github.com/AsiaeeLab/tcell-antigen-hierarchy and will be archived with a permanent DOI upon publication.

## Acknowledgments

We thank the authors of the Tarke, Saini, Panda, Heide, and Lindestam Arlehamn studies for making donor- and peptide-level human T-cell screening tables publicly available. This work was supported by institutional resources at Vanderbilt University Medical Center. S.M. is supported by National Institutes of Health grants 1R21AI203182-01, 2P30AI110527 (Tennessee Center for AIDS Research), 1P01HL174442-01A1, 1U54AG089326 (Vanderbilt-coordinated human Virome Collaborative Center, V2C2), 1U24OD035523 (ECHO Laboratory Core at Vanderbilt), and 2R01AI077505.

## Author contributions

A.A. conceived the denominator-reconstruction framework, implemented the statistical analyses, and wrote the manuscript. S.M. contributed immunological framing, biological interpretation, and critical revision of the manuscript. All authors read and approved the final manuscript.

## Additional information

Supplementary information is available at *Cellular & Molecular Immunology*’s website. **Supplementary Tables S1–S10 (PDF).** Full odds ratios, confidence intervals, and *P*-values for the SARS-CoV-2 class II hierarchy, *Mycobacterium tuberculosis* paralog analyses, denominator-reconstruction checks, feature-null evaluations, observed class I positive-record summaries, fixed-depth recurrence, external cohort validations, screen summaries, and data sources.

## Supplementary Information

**Figure S1:**
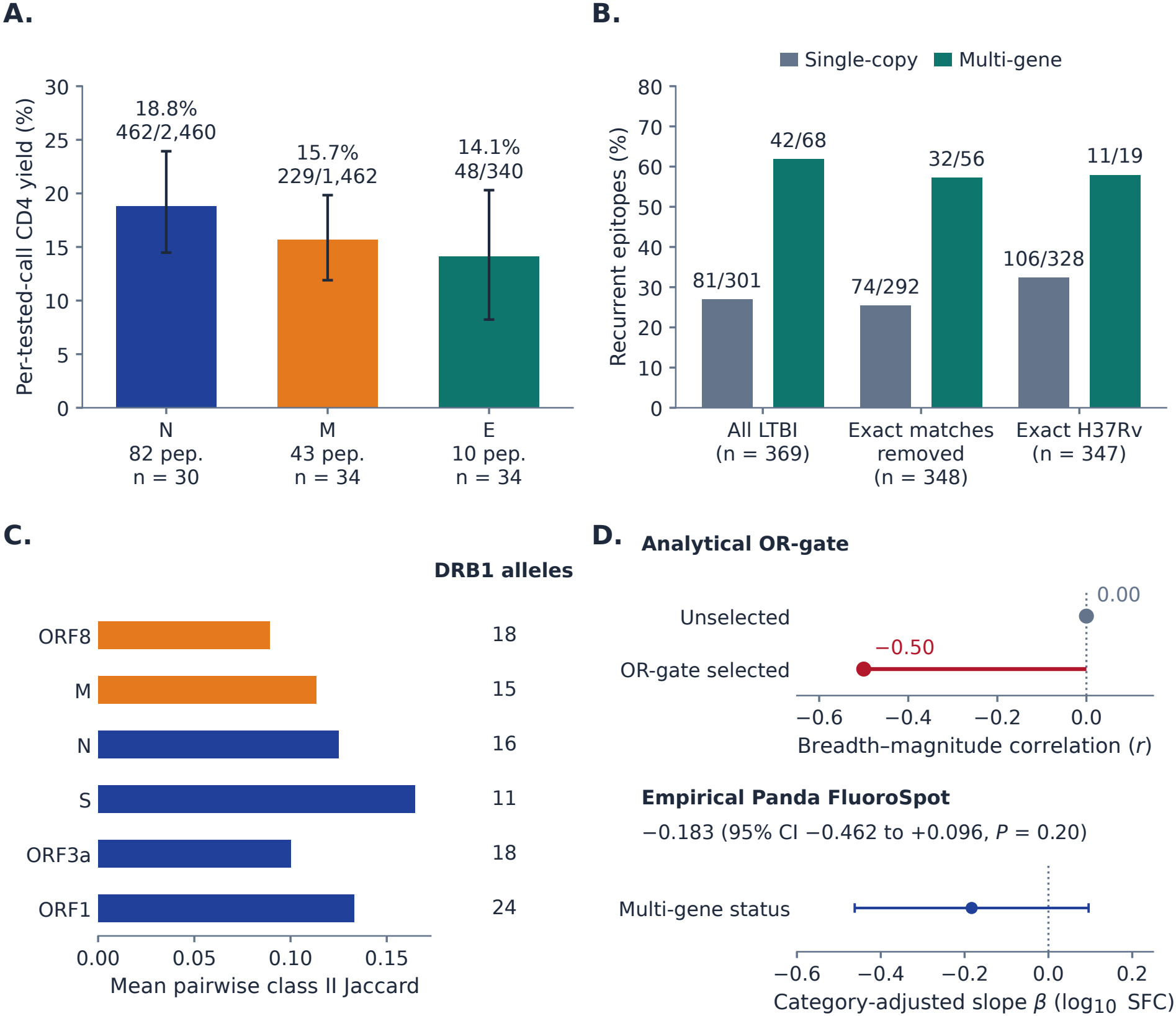
External cohort replications, donor class II HLA sharing, and deconvolution-rule audit. **A.** Independent COVID-19 CD4 validation in Heide et al. (34 patients tested on 43 M and 10 E 15-mers; 30 of those 34 patients tested on 82 N 15-mers; 4,262 calls overall) showing whole-protein per-tested-call yields with 95% patient-bootstrap intervals and the raw-to-normalized N/M ratio compression (2.02*×* raw hits to 1.20*×* per call, 95% CI 1.04–1.39, *P* = 0.022; published Table S6 peaks in Supplementary Table S7). **B.** Independent latent-tuberculosis validation in Lindestam Arlehamn et al. (28 reported LTBI donors; 29 donor IDs in Table S3) comparing single-copy (slate) versus multi-gene (teal) recurrence across all 369 epitopes, 348 exact-match-purged epitopes, and 347 exact H37Rv-matched epitopes, annotated with recurrent/total counts. **C.** Mean pairwise four-digit class II HLA Jaccard similarity (HLA-DPB1, -DQB1, -DRB1) across the donor subsets tested per SARS-CoV-2 ORF in Tarke et al., aligned with distinct HLA-DRB1 allele counts per subset. **D.** Separately scaled audit of Panda’s either-or deconvolution gate. Top: analytical breadth–magnitude Pearson correlation (*r*) shifting from 0.00 before selection to *−*0.50 after either-or gating under independent balanced criteria. Bottom: empirical category-adjusted regression slope *β* (log_10_ SFC units) of multi-gene status (*−*0.183, 95% CI *−*0.462 to +0.096, *P* = 0.20).

**Table S1:**
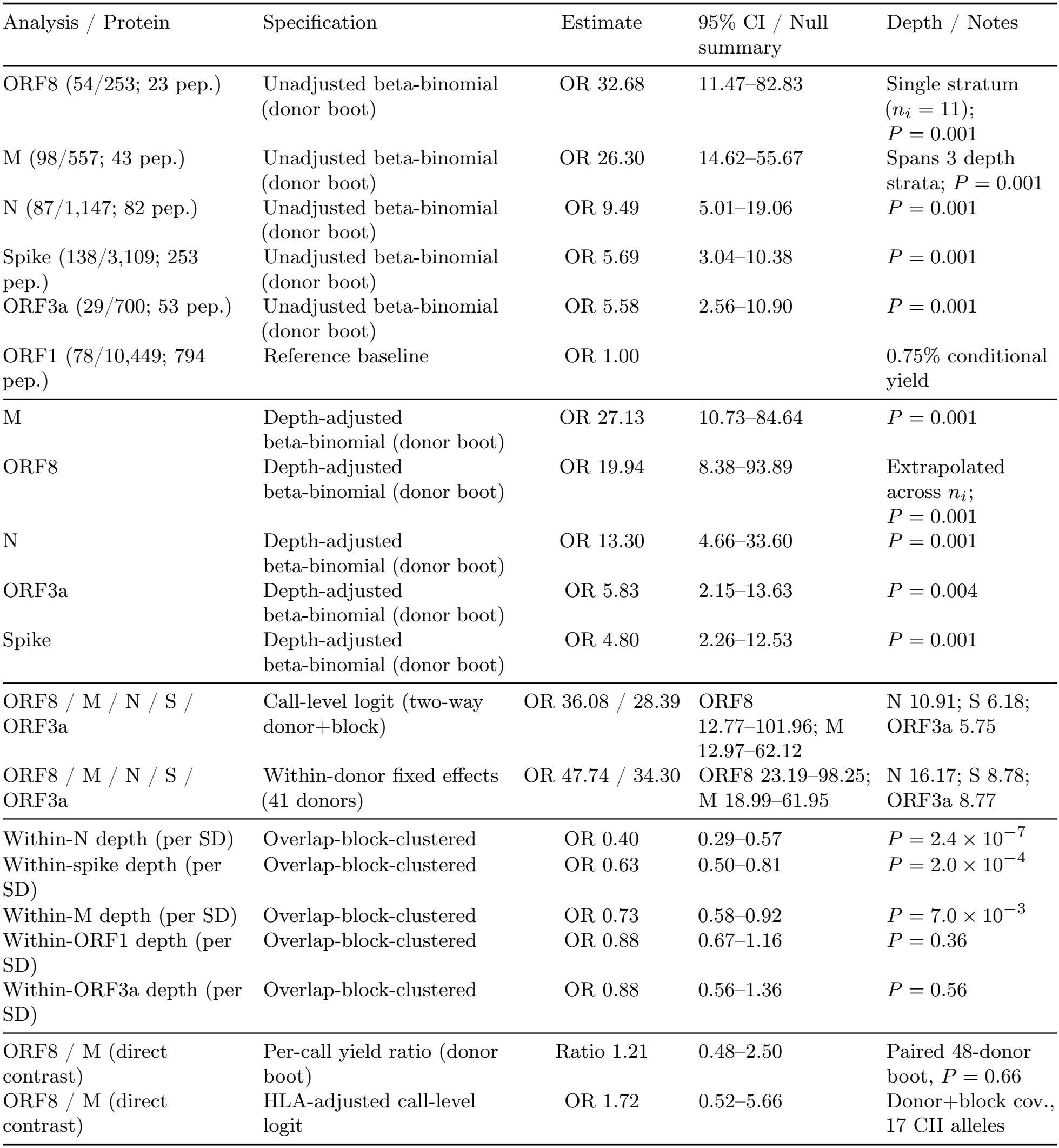
SARS-CoV-2 class II ORF beta-binomial donor-cluster bootstrap, two-way cluster, within-donor fixed-effects, direct ORF8/M contrasts, and blocked-permutation statistics. Donor-cluster bootstrap resamples whole donors across 2,000 replicates (48 roster donors; 41 CD4-tested donors) relative to the ORF1 reference (794 peptides, including 388 in nsp3). Two-way cluster logits apply Cameron–Gelbach–Miller standard errors jointly over 41 donors and 420 three-peptide overlap blocks. Within the single ORF8 testing stratum (*n_i_* = 11), ORF8 peptides raise the stratum positive rate from 4.8% without ORF8 to 6.9% with it; M peptides span depths 12, 13, and 15, leaving no common-depth stratum for the direct ORF8/M contrast. Blocked permutations shuffle ORF labels in contiguous three-peptide blocks across 200,000 draws (observed heterogeneity 1.78 *×* 10*^−^*^3^; blocked null mean 4.46 *×* 10*^−^*^5^, SD 3.11 *×* 10*^−^*^5^, maximum 5.00 *×* 10*^−^*^4^, *z* = 55.7, 3.6 times maximum, exact (*b* + 1)*/*(*B* + 1) Monte Carlo *P* = 5.00 *×* 10*^−^*^6^; five-peptide blocks *z* = 38.4, 2.5 times maximum). Peptide-level recurrence (*R_i_ ≥* 2) counts across the six antigen groups are 15/23 (65.2%) in ORF8, 27/43 (62.8%) in M, 22/82 (26.8%) in N, 7/53 (13.2%) in ORF3a, 27/253 (10.7%) in spike, and 11/794 (1.4%) in ORF1 (109/1,248 total).

| Analysis / Protein | Specification | Estimate | 95% CI / Null summary | Depth / Notes |
|---|---|---|---|---|
| ORF8 (54/253; 23 pep.) | Unadjusted beta-binomial (donor boot) | OR 32.68 | 11.47–82.83 | Single stratum (*n<sub>i</sub>* = 11); *P* = 0.001 |
| M (98/557; 43 pep.) | Unadjusted beta-binomial (donor boot) | OR 26.30 | 14.62–55.67 | Spans 3 depth strata; *P* = 0.001 |
| N (87/1,147; 82 pep.) | Unadjusted beta-binomial (donor boot) | OR 9.49 | 5.01–19.06 | *P* = 0.001 |
| Spike (138/3,109; 253 pep.) | Unadjusted beta-binomial (donor boot) | OR 5.69 | 3.04–10.38 | *P* = 0.001 |
| ORF3a (29/700; 53 pep.) | Unadjusted beta-binomial (donor boot) | OR 5.58 | 2.56–10.90 | *P* = 0.001 |
| ORF1 (78/10,449; 794 pep.) | Reference baseline | OR 1.00 |  | 0.75% conditional yield |
| M | Depth-adjusted beta-binomial (donor boot) | OR 27.13 | 10.73–84.64 | *P* = 0.001 |
| ORF8 | Depth-adjusted beta-binomial (donor boot) | OR 19.94 | 8.38–93.89 | Extrapolated across *n<sub>i</sub>*; *P* = 0.001 |
| N | Depth-adjusted beta-binomial (donor boot) | OR 13.30 | 4.66–33.60 | *P* = 0.001 |
| ORF3a | Depth-adjusted beta-binomial (donor boot) | OR 5.83 | 2.15–13.63 | *P* = 0.004 |
| Spike | Depth-adjusted beta-binomial (donor boot) | OR 4.80 | 2.26–12.53 | *P* = 0.001 |
| ORF8 / M / N / S / ORF3a | Call-level logit (two-way donor+block) | OR 36.08 / 28.39 | ORF8 12.77–101.96; M 12.97–62.12 | N 10.91; S 6.18; ORF3a 5.75 |
| ORF8 / M / N / S / ORF3a | Within-donor fixed effects (41 donors) | OR 47.74 / 34.30 | ORF8 23.19–98.25; M 18.99–61.95 | N 16.17; S 8.78; ORF3a 8.77 |
| Within-N depth (per SD) | Overlap-block-clustered | OR 0.40 | 0.29–0.57 | *P* = 2.4 × 10<sup>−7</sup> |
| Within-spike depth (per SD) | Overlap-block-clustered | OR 0.63 | 0.50–0.81 | *P* = 2.0 × 10<sup>−4</sup> |
| Within-M depth (per SD) | Overlap-block-clustered | OR 0.73 | 0.58–0.92 | *P* = 7.0 × 10<sup>−3</sup> |
| Within-ORF1 depth (per SD) | Overlap-block-clustered | OR 0.88 | 0.67–1.16 | *P* = 0.36 |
| Within-ORF3a depth (per SD) | Overlap-block-clustered | OR 0.88 | 0.56–1.36 | *P* = 0.56 |
| ORF8 / M (direct contrast) | Per-call yield ratio (donor boot) | Ratio 1.21 | 0.48–2.50 | Paired 48-donor boot, *P* = 0.66 |
| ORF8 / M (direct contrast) | HLA-adjusted call-level logit | OR 1.72 | 0.52–5.66 | Donor+block cov., 17 CII alleles |

**Table S2:** *M. tuberculosis* primary 174-epitope paralog multiplicity, three-way H37Rv classification, family-size conditioning, Mantel–Haenszel stratification, and OR-gate selection audit. Primary multi-mapped versus single-copy recurrence across all 174 identified epitopes is 6 of 12 (50.0%) against 19 of 162 (11.7%; odds ratio 7.53, 95% CI 1.78–30.82, Fisher *P* = 2.5 *×* 10*^−^*^3^; Spearman *ρ* = 0.298, *P* = 6.6 *×* 10*^−^*^5^). Exact H37Rv proteome matching separates multi-copy (6/9, 66.7%), verified single-copy (17/144, 11.8%), and H37Rv-unmatched (2/21, 9.5%; direct multi vs. verified single OR 14.94; grouping all 165 others OR 15.37). Stratified Mantel–Haenszel across mutually exclusive ATB116 (113) and MTB300 (61) prior-recognition annotations yields odds ratio 6.97 (95% CI 1.66–29.25; continuity-corrected *χ*^2^ = 7.34, *P* = 6.7 *×* 10*^−^*^3^). Unconditioned gene-family collapse confounds family size with opportunity (mean reported epitopes 5.43 vs. 1.55 in active TB; 6.56 vs. 1.47 in latent TB); exact hypergeometric convolution conditioning on reported family size gives one-sided *P* = 0.180 (active) and *P* = 0.176 (latent). Five-nearest-neighbor composition and composition-plus-ICS matched controls can select at most 3 distinct multi-gene peptides per 25-peptide draw (2 in provenance-matched draws), making the observed 6 unreachable; their inferential multiplicity *P* -values are therefore unavailable and retired (the separate provenance-matched functional-category test remains valid in Table S3).

| Comparison / Subset | Sample or Contrast | Statistic | 95% CI or Null | *P*-value / Exceedance |
|---|---|---|---|---|
| All identified epitopes (primary) | 6 / 12 vs. 19 / 162 (*n* = 174) | OR 7.53 | 1.78–30.82 (*ρ* = 0.298) | 2.5 × 10<sup>−3</sup> |
| Exact H37Rv multi vs. single | 6 / 9 vs. 17 / 144 (+2/21 unm.) | OR 14.94 | 2.79–97.71 | 3.8 × 10<sup>−4</sup> |
| Sequence clusters (≥ 8 aa) | 6 / 10 vs. 13 / 125 (*n* = 135) | OR 12.92 | 2.59–68.56 | 5.3 × 10<sup>−4</sup> |
| Disjoint gene families (unadjusted) | 4 / 7 vs. 8 / 88 (*n* = 95) | OR 13.33 | 1.81–102.50 (mean sizes 5.43 vs. 1.55) | 4.4 × 10<sup>−3</sup> |
| Active TB, exact family-size strata | 95 families (4 rec. multi-gene) | Exact conv. | Mean sizes 5.43 vs. 1.55 | 0.180 (one-sided) |
| Latent TB, exact family-size strata | 195 families (12 rec. multi-gene) | Exact conv. | Mean sizes 6.56 vs. 1.47 | 0.176 (one-sided) |
| Downstream PC85/PC71 ICS subset | 6 / 10 vs. 18 / 146 (*n* = 156) | OR 10.67 | 2.23–55.17 (*ρ* = 0.346) | 1.0 × 10<sup>−3</sup> |
| Low-complexity masked | 6 / 9 vs. 17 / 142 (*n* = 151) | OR 14.71 | *ρ* = 0.383 | 4.1 × 10<sup>−4</sup> |
| ICS subset + masked | 6 / 9 vs. 16 / 127 (*n* = 136) | OR 13.88 | *ρ* = 0.390 | 5.7 × 10<sup>−4</sup> |
| 15-proteome panel match | 6 / 10 vs. 18 / 151 (*n* = 161) | OR 11.08 | *ρ* = 0.348 | 8.4 × 10<sup>−4</sup> |
| ATB116 / MTB300 (MH stratified) | 113 ATB116 (OR 17.33) / 61 MTB300 (OR 4.88) | OR 6.97 | 1.66–29.25 | 6.7 × 10<sup>−3</sup> |
| Cell-wall + PE/PPE only | 113 epitopes | OR 5.24 |  | 0.014 |
| Composition, 5-nearest controls | 25 peptides/draw (2,000 draws) | Obs. 6 | Upper bound 3, attained 3 | Unavailable (unreach.) |
| Composition + ICS, 5-nearest | 25 peptides/draw (2,000 draws) | Obs. 6 | Upper bound 3, attained 3 | Unavailable (unreach.) |
| Category-adjusted log<sub>10</sub> SFC | OLS multi slope (8 categories) | −0.183 | −0.462 to +0.096 (collider *r* = −0.50) | 0.20 (null) |
| Copy count vs. 15-strain cons. | Spearman (*n* = 174) | *ρ* = −0.138 |  | 0.069 |

**Table S3:** Denominator-reconstruction checks, stratification confounding, and sequence anomalies. The separate provenance-, pool-, and composition-matched functional-category permutation in *M. tuberculosis* reached 25/25 two-category confinement in 2 of 2,000 draws (null mean 82.1%, exact (*b* + 1)*/*(*B* + 1) Monte Carlo *P* = 0.0015), distinct from the retired 5-nearest-neighbor gene-multiplicity control test (Table S2). Across all 174 *M. tuberculosis* epitopes, 13 published strings occur in none of the 15 complete MTBC proteomes (eight differ from H37Rv by a single residue and five by three to seven residues; nine Rv tags required stripping trailing footnote symbols); in Rv0288, H37Rv encodes EDLVRAYHAMSSTHE whereas the published table prints EDLVRAYHSMSSTHE.

| Screen / Check | Contrast / Strata | Estimate | 95% CI or Range | *P*-value |
|---|---|---|---|---|
| Class I two-tier gate | ORF1ab (≤ 0.50%) / non-ORF1 (≤ 1.00%) | *ρ* = 0.535; 117 pairs | NetMHCpan max 0.500% / 0.998% vs. MHCflurry > 10% |  |
| *Mtb* two-category share | Pooled (25/25 vs. 64.9%) | Hypergeom. | ATB116 49.6% (4.4% rec.); MTB300 93.4% (32.8% rec.) | 7.1 × 10<sup>−6</sup> |
| *Mtb* two-category share | Within ATB116 / MTB300 | Stratified |  | 0.027 / 0.194 |
| Class II cross-variant cons. | Unadjusted (per SD) | OR 0.86 | 0.77–0.95 (ORF1 mean 0.98; spike 84%) | 4.1 × 10<sup>−3</sup> |
| Class II cross-variant cons. | ORF-adjusted (per SD) | OR 1.08 | 0.94–1.23 | 0.28 |

**Table S4:**
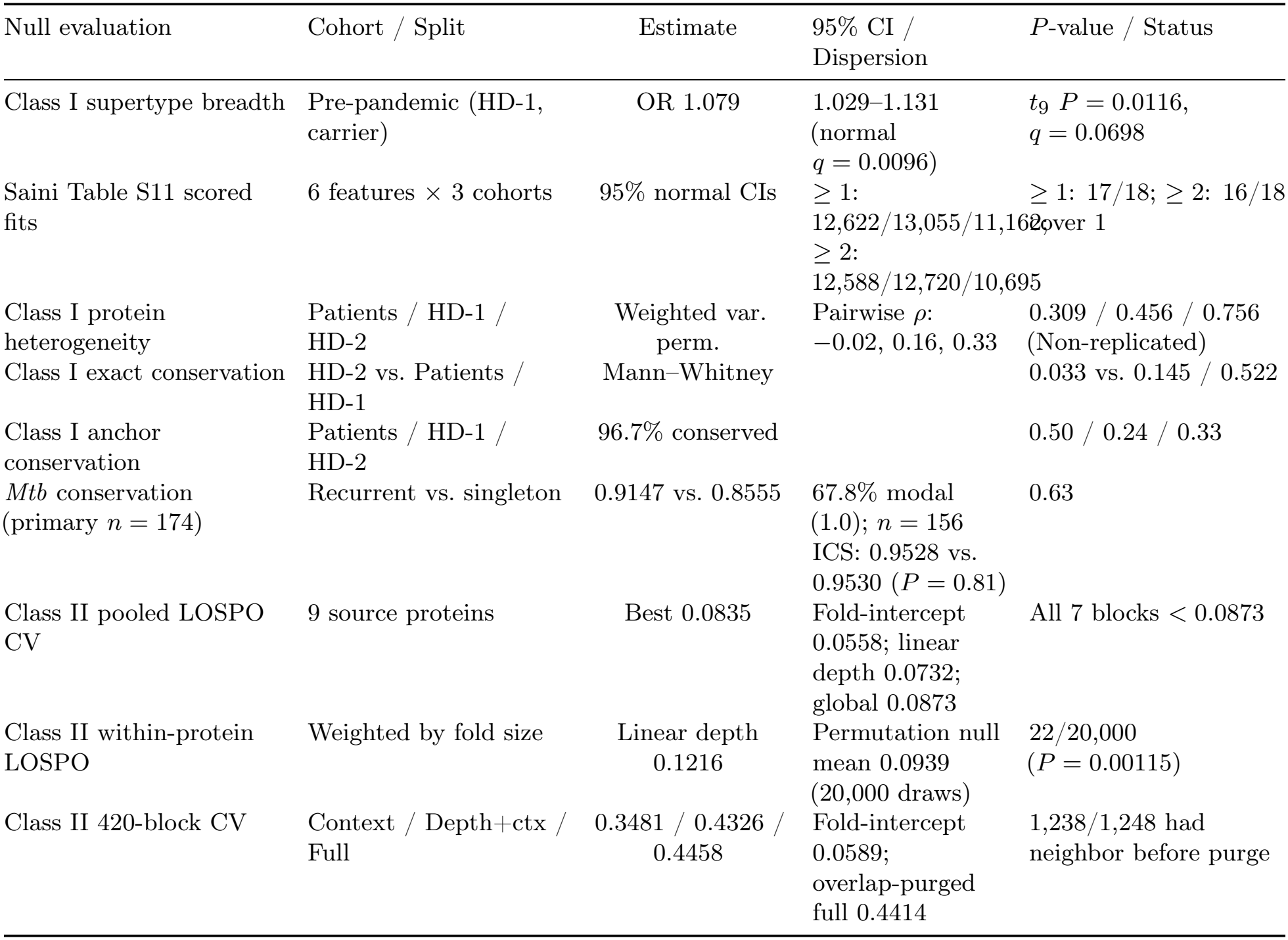
Null evaluations: class I presentation breadth (carrier and Table S11 scored denominators), all-174 conservation, grouped cross-validation with weighted within-protein depth and overlap purging, and cross-cohort replication. Across six MHCflurry presentation-breadth metrics in three class I cohorts, standardized beta-binomial odds ratios span 0.95 to 1.17 with 17 of 18 normal-reference intervals covering unity under carrier denominators (17/18 at Table S11 scored depth *≥* 1 [12,622 / 13,055 / 11,162 obs.], 16/18 at depth *≥* 2 [12,588 / 12,720 / 10,695 obs.]). The sole carrier-based normal-reference BH discovery (HD-1 supertype breadth, *q* = 0.0096) loses significance under a *t*_9_ reference for 10 protein clusters (*P* = 0.0116, *q* = 0.0698); scored-denominator HD-1 supertype breadth gives normal *q* = 0.0320 / 0.0269 (*t*_9_ *q* = 0.1272 / 0.1160) and does not replicate across cohorts. Across the three class I cohorts (13, 40, and 28 recurrent pairs), pairwise protein-ranking Spearman correlations are *−*0.02, 0.16, and 0.33. In SARS-CoV-2 class II cross-validation under strict in-fold standardization, pooled LOSPO intercept is 0.0558 (9 proteins; training/held-out prevalence correlation *−*0.745) versus 0.0873 global recurrence; weighting AP inside each held-out protein gives 0.1216 for linear depth versus 0.0939 permutation null (22/20,000 exceedances, *P* = 0.00115). In 420-block holdout, purging every training peptide overlapping a held-out peptide on the same protein yields full-model pooled AP 0.4414.

| Null evaluation | Cohort / Split | Estimate | 95% CI / Dispersion | *P*-value / Status |
|---|---|---|---|---|
| Class I supertype breadth | Pre-pandemic (HD-1, carrier) | OR 1.079 | 1.029–1.131 (normal *q* = 0.0096) | *t*<sub>9</sub> *P* = 0.0116, *q* = 0.0698 |
| Saini Table S11 scored fits | 6 features × 3 cohorts | 95% normal CIs | ≥ 1: 12,622/13,055/11,162; ≥ 2: 12,588/12,720/10,695 | ≥ 1: 17/18; ≥ 2: 16/18 cover 1 |
| Class I protein heterogeneity | Patients / HD-1 / HD-2 | Weighted var. perm. | Pairwise *ρ*: −0.02, 0.16, 0.33 | 0.309 / 0.456 / 0.756 (Non-replicated) |
| Class I exact conservation | HD-2 vs. Patients / HD-1 | Mann–Whitney |  | 0.033 vs. 0.145 / 0.522 |
| Class I anchor conservation | Patients / HD-1 / HD-2 | 96.7% conserved |  | 0.50 / 0.24 / 0.33 |
| *Mtb* conservation (primary *n* = 174) | Recurrent vs. singleton | 0.9147 vs. 0.8555 | 67.8% modal (1.0); *n* = 156 ICS: 0.9528 vs. 0.9530 (*P* = 0.81) | 0.63 |
| Class II pooled LOSPO CV | 9 source proteins | Best 0.0835 | Fold-intercept 0.0558; linear depth 0.0732; global 0.0873 | All 7 blocks < 0.0873 |
| Class II within-protein LOSPO | Weighted by fold size | Linear depth 0.1216 | Permutation null mean 0.0939 (20,000 draws) | 22/20,000 (*P* = 0.00115) |
| Class II 420-block CV | Context / Depth+ctx / Full | 0.3481 / 0.4326 / 0.4458 | Fold-intercept 0.0589; overlap-purged full 0.4414 | 1,238/1,248 had neighbor before purge |

**Table S5:** Observed values among positive SARS-CoV-2 class I multimer records, carrier opportunities, and Table S11 scored observations. Positive peptide–allele records from Saini et al. supplementary tables (S4, S7a, S7b) were verified directly alongside genotype carrier opportunities (16,852; 19,564; 23,511) and Table S11 library-matched scored observations (12,622; 13,055; 11,162); all positive rows obey Saini’s decision rule (log_2_ fold-change *>* 2 and *P <* 0.001) and every positive numerator agrees across all 9,423 cohort-by-pair entries. Eighteen COVID-19 patients were screened with DNA-barcoded multimers (16 with positive hits, 2 with zero), whereas 41 represents the broader hospitalized-plus-outpatient HLA-genotype table. One peptide (FYYVWKSYV in ORF3a) is positive on both HLA-C*06:02 and HLA-C*07:02 (122 unique positive sequences across 123 positive pairs), and one genotype entry in patient block BC111 recorded as a time value (69:01:01) was restored to unscreened HLA-A*69:01:01.

| Cohort (Supplement) | Positive rows (pairs; rec.) | Min log<sub>2</sub> FC | Med. log<sub>2</sub> FC | Max *P* | Carrier opp. / S11 scored obs. |
|---|---|---|---|---|---|
| COVID-19 patients (S4) | 142 (123; 13; 122 seqs) | 2.034 | 2.864 | 9.996 × 10<sup>−4</sup> | 16,852 / 12,622 (18 scr., 2–9/allele) |
| Pre-pandemic, HD-1 (S7a) | 278 (215; 40) | 2.012 | 2.725 | 9.792 × 10<sup>−4</sup> | 19,564 / 13,055 (18 scr., 2–11/allele) |
| High-risk seroneg., HD-2 (S7b) | 217 (179; 28) | 2.021 | 2.935 | 9.951 × 10<sup>−4</sup> | 23,511 / 11,162 (18 scr., 20 geno.) |

**Table S6:** SARS-CoV-2 class II exact hypergeometric fixed-depth recurrence *q_i_*(*m*), bootstrap support, 4-digit class II HLA pool sharing, HLA-adjusted odds ratios, and Manski selection bounds. Fixed-depth *q_i_*(10) uses all 1,248 retained peptides (*n_i_ ≥* 10) with 95% donor-cluster bootstrap intervals conditional on bootstrap support; for ORF8, 610 of 2,000 draws were dropped because all 23 ORF8 peptides fell below depth 10 (1,390 eligible draws). Sensitivities at *m* = 8 and *m* = 12 appear alongside. Donor HLA pools summarize all 41 CD4-tested donors (HLA-DPB1, -DQB1, -DRB1). HLA-adjusted odds ratios adjust call-level two-way clustered logits for all 17 linearly independent common 4-digit class II alleles (HLA-DQB1*02:01 pruned for exact linkage disequilibrium with HLA-DRB1*03:01). Manski bounds span worst-case untested-as-zero to untested-as-positive imputation over the 48-donor roster.

| ORF | *q<sub>i</sub>*(10) (95% CI) | Used / drop | *m* = 8 / *m* = 12 | Donor HLA-II pool (Jacc.) | HLA-adj. OR | Manski |
|---|---|---|---|---|---|---|
| ORF8 | 59.7% (28.0–82.6%) | 1,390 / 610 | 48.6% / n/a | 11 d., 18 DRB1 (0.089) | 39.58 (13.1–119.2) | 4.9–82.0% |
| M | 48.3% (14.3–64.9%) | 1,964 / 36 | 38.5% / 57.4% | 18 d., 15 DRB1 (0.113) | 23.00 (9.3–56.8) | 4.8–77.8% |
| N | 21.4% (6.0–34.6%) | 1,996 / 4 | 16.9% / 25.1% | 20 d., 16 DRB1 (0.125) | 10.29 (4.2–24.9) | 2.2–73.1% |
| S | 8.7% (1.1–22.2%) | 1,984 / 16 | 6.5% / 7.2% | 17 d., 11 DRB1 (0.165) | 5.31 (2.1–13.2) | 1.1–75.5% |
| ORF3a | 9.0% (0.0–22.0%) | 1,957 / 43 | 6.0% / 9.6% | 16 d., 18 DRB1 (0.100) | 6.68 (2.6–17.4) | 1.1–73.6% |
| ORF1 | 0.9% (0.5–4.1%) | 1,997 / 3 | 0.6% / 1.1% | 29 d., 24 DRB1 (0.133) | Reference (1.00) | 0.2–72.8% |

**Table S7:** Independent external cohort validations in COVID-19 CD4 (Heide et al., 2021) and latent tuberculosis (Lindestam Arlehamn et al., 2013). Heide et al. assayed 135 overlapping 15-mers after ten-day in vitro expansion across 34 patients for M (43 peptides; 1,462 calls) and E (10 peptides; 340 calls) and across 30 of those 34 patients for N (82 peptides; 2,460 calls; 4,262 calls overall; spike and ORF8 not screened); 30 identical patients were tested on all three proteins. Published Table S6 single-peptide peak frequencies have smallest common integer bases of 36 (M and E) and 32 (N), which do not match S1/S2 patient counts and have unverified participant denominators. Lindestam Arlehamn et al. reported 28 LTBI donors in the pool screen and listed 369 unique epitopes (mixed or unspecified phenotype; 93 with explicit CD4 donor records) across 29 distinct donor identifiers in Table S3, of which 348 lack exact matches in Panda et al. and 336 share fewer than eight contiguous residues.

| External cohort | Comparison | Observed summary | Inference |
|---|---|---|---|
| Heide et al. COVID-19 (34 patients; 30 on N) | Whole-protein yield: N vs. M vs. E | N 462/2,460 (18.78%), M 229/1,462 (15.66%), E 48/340 (14.12%) | N/M ratio 1.199 (boot *P* = 0.022) |
| Heide et al. common patients (30 patients) | Identical 30 patients across 135 peptides | N 462/2,460 (18.78%), M 205/1,290 (15.89%), E 48/300 (16.00%) | N/M ratio 1.182 (boot *P* = 0.016) |
| Heide et al. Table S6 peaks | M, N, and E peak frequencies | M: Mem_P30 26/36 (72.22%), Mem_P36 24/36 (66.67%); N: Ncl_P17 & Ncl_P18 each 18/32 (56.25%); E: Env_P12 13/36 (36.11%) | Min. common base; participant count unverified |
| Lindestam Arlehamn et al. LTBI (all 369) | Multi-locus Rv (≥ 2) vs. single-locus | 42/68 (61.8%) vs. 81/301 (26.9%) | OR 4.39 (2.44–7.94), Fisher *P* = 1.3 × 10<sup>−7</sup> |
| Lindestam Arlehamn et al. non-Panda (*n* = 348) | Excluding 21 exact Panda matches | 32/56 (57.1%) vs. 74/292 (25.3%) | OR 3.93 (2.08–7.43), Fisher *P* = 5.9 × 10<sup>−6</sup> |
| Lindestam Arlehamn et al. 8-aa purged (*n* = 336) | Excluding shared ≥ 8-residue segments | 27/48 (56.2%) vs. 71/288 (24.7%) | OR 3.93 (1.99–7.77), Fisher *P* = 2.4 × 10<sup>−5</sup> |
| Lindestam Arlehamn et al. exact H37Rv (*n* = 347) | Exact H37Rv multi vs. verified single | 11/19 (57.9%) vs. 106/328 (32.3%) | OR 2.88 (1.02–8.48), Fisher *P* = 0.043 |
| Lindestam Arlehamn et al. explicit CD4 (*n* = 93) | Explicit CD4-positive records only | 25/33 (75.8%) vs. 37/60 (61.7%) | OR 1.94 (0.69–5.82), Fisher *P* = 0.250 |
| Lindestam Arlehamn et al. families (*n* = 195) | Unadjusted vs. exact family-size strata | 12/16 (75.0%) vs. 48/179 (26.8%); sizes 6.56 vs. 1.47 | Unadj. OR 8.19 (2.31–36.07, *P* = 1.9 × 10<sup>−4</sup>); size-cond. *P* = 0.176 |

**Table S8:** The three primary screens and the denominator each one supports.

| Screen | Library | Donors | Denominator reconstructed | Recurrent, with its own denominator |
|---|---|---|---|---|
| Tarke SARS-CoV-2 class II | 1,248 peptides tested in ≥ 5 donors; 16,215 calls | 10–17 per peptide (41 HLA-typed CD4 donors) | Complete tri-state donor matrix, conditional on antigen-level response | 8.7% (109 of 1,248 tested peptides) |
| Panda *Mycobacterium tuberculosis* | 20,610 predicted + 517 overlapping peptides; 174 identified epitopes | 21 participants in pool screen | Reported responder counts across 174 identified epitopes (max 3 vs. up to 5 in Fig. 1b; 156 carry ICS pool labels) | 14% (25 of 174 identified epitopes), each at ≥ 2 reported responders |
| Saini SARS-CoV-2 class I | 3,141 tested peptide–allele pairs; 2,229 library peptides; 10 alleles | 18 screened patients (41 genotyped); 18 HD-1; 18 screened, 20 genotyped HD-2 | Carrier opportunities (16,852 / 19,564 / 23,511) and Table S11 scored observations (12,622 / 13,055 / 11,162) | 11% (13 of 123 positive patient peptide–allele pairs; 122 unique peptides) |

**Table S9:** What reconstructing the denominator found in three published screens.

| Property | Measured | Consequence |
|---|---|---|
| Two-tier predictor gating in library selection | 100% of ORF1ab pairs ≤ 0.50% and non-ORF1 pairs ≤ 1.00% NetMHCpan rank; *ρ* = 0.535 vs. MHCflurry with 3.7% (117 of 3,141) discordant | Library entry is pre-truncated on binding rank, and binder status diverges across predictors |
| Downstream ICS pool labels vs. primary discovery | 10% (18 of 174) of identified *Mycobacterium tuberculosis* epitopes lack PC85/PC71 ICS labels (5.6% [1 of 18] vs. 15% [24 of 156] recurrent) | All 174 identified epitopes form the primary analysis set; the 156-epitope ICS subset is evaluated in sensitivity |
| Reported sequences absent from sampled proteomes | 7.5% (13 of 174) occur in none of 15 MTBC proteomes; 8 lie one residue from H37Rv (including recurrent TB10.4) | Table S3 documents one reference versus published string; three-way H37Rv audit separates unmatched rows |
| Unreachable 5-NN multiplicity controls & family-size confounding | 5-NN draws cap at 3 per 25 distinct controls (2 per 25 provenance-matched) vs. 6 per 25 observed; multi-gene families average 5.43 (active) and 6.56 (latent) reported peptides vs. 1.55 and 1.47 | 5-NN multiplicity *P*-values retired; size-conditioned family *P* = 0.180 (active) and 0.176 (latent); exact-H37Rv, filtered, and prior-pool-stratified peptide analyses survive |
| Apparent association driven by stratification variable | *Mycobacterium tuberculosis* category enrichment *P* = 7.1 × 10<sup>−6</sup> pooled, 0.027 and 0.194 within ATB116/MTB300; class II conservation OR 0.86 unadjusted, 1.08 ORF-adjusted | Unadjusted analyses reflect megapool composition or viral protein identity rather than peptide-level biology alone |

**Table S10:**
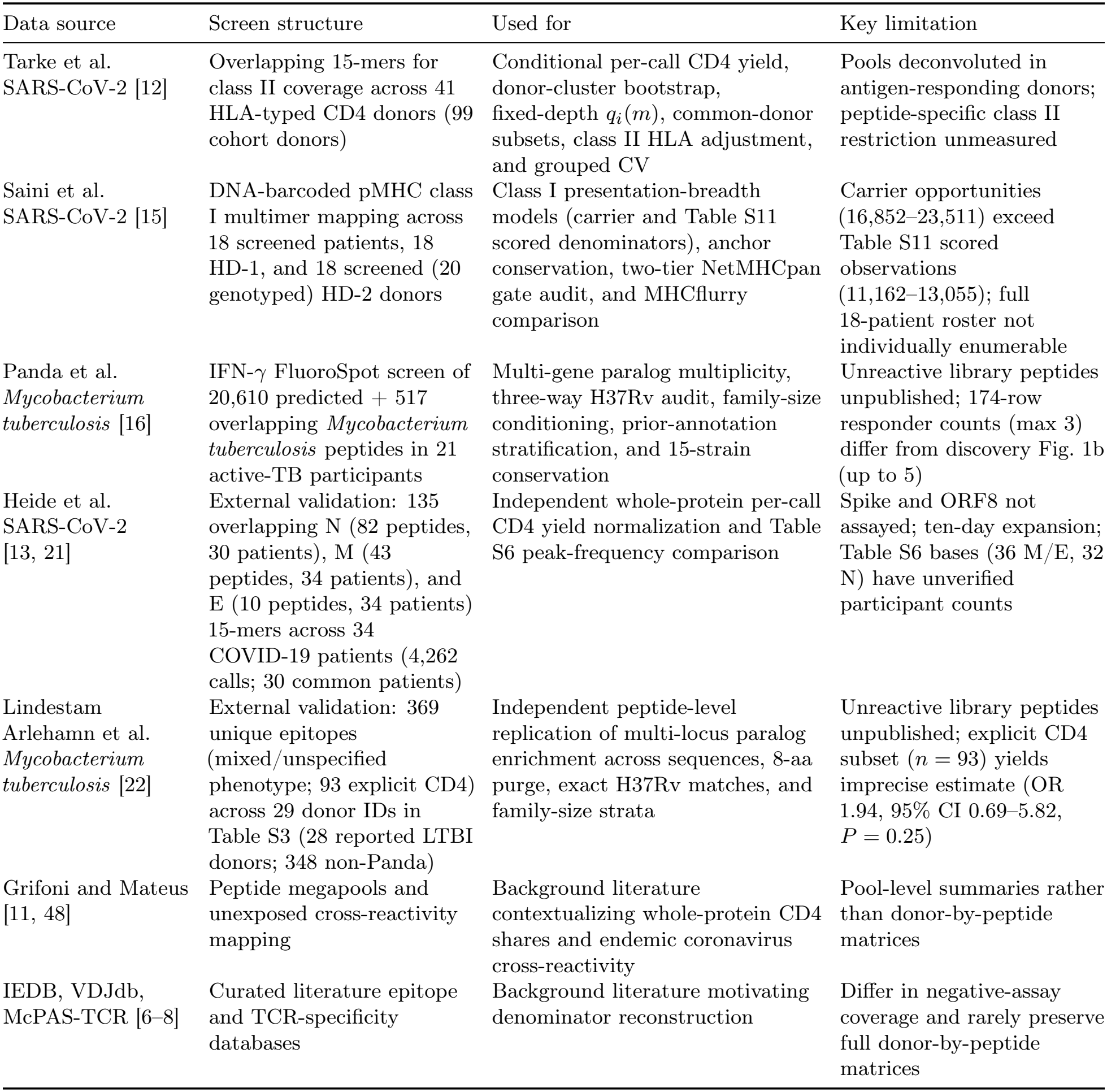
Primary, external validation, and supporting data sources. Summary of screen architecture, analytical role, and structural denominator constraints for each resource.

